# Bridging protein and nucleic-acid pockets for structure-based small-molecule design

**DOI:** 10.64898/2026.12.16.774698

**Authors:** Letian Gao, Yi Li, Wenbiao Zhou, Jiahao Chen, Wenjin Wan, Yuxuan Mo, Bing Su, Xing Li, Zhi John Lu

## Abstract

Deep learning methods for structure-based ligand generation are less developed for nucleic acids than for proteins. The scarcity of nucleic-acid–ligand complex structures limits model training, and protein-specific representations hinder the direct application of existing methods to nucleic-acid targets. Here, we present Nucleic2smol, a Bayesian flow–based framework that transfers supervision from protein–ligand complexes to nucleic-acid binding pockets using shared physicochemical descriptors and learns priors for pocket-conditioned generation through cross-modal distillation of simulated electron-density maps. On curated RNA benchmarks, Nucleic2smol outperformed six baseline generators in retrospective reference-ligand recovery, docking performance, drug-likeness, and synthetic accessibility. We then evaluated generated candidates experimentally against two targets. For the Clivia RNA aptamer, the predominant generated scaffold, 2,4-diphenylquinoline, bound the aptamer pocket and reduced cognate dye fluorescence in solution and in cells, with a measured DC**_50_** of 3.3 ***µ***M. For the KRAS promoter DNA G-quadruplex, a prioritised candidate reduced thioflavin T fluorescence in a competition assay (DC**_50_**, 22.4 ***µ***M) and reduced transcription in cells. These results demonstrate that knowledge from protein pockets and ligands can be transferred to support structure-based ligand generation for nucleic acids.

---

Small molecules that bind specific nucleic-acid structures can modulate gene expression, RNA processing, translation, and other biological processes, opening new opportunities for therapeutic intervention [1, 2]. However, structure-based molecular design for nucleic acids remains far less developed than for proteins. Recent advances in three-dimensional molecular generation have enabled the design of ligands directly conditioned on protein binding pockets [3–6]. In contrast, computational approaches for nucleic-acid targets have primarily focused on predicting ligand interactions, screening existing compounds and identifying potential binding pockets [7–12]. Methods for generating new three-dimensional ligands directly from specified DNA or RNA binding pockets remain limited, restricting the exploration of chemical space for nucleic-acid-targeted drug discovery.

A major obstacle is the scarcity of nucleic-acid–ligand complex structures. Protein-targeted generation methods benefit from extensive collections of experimentally resolved complexes and large-scale docking data [13, 14], whereas our curated nucleic-acid–ligand dataset, retrieved from the whole Protein Data Bank (PDB) and made nonredundant by sequence and structure similarity, contains only 718 complex records [2, 7, 8, 15], of which 353 are used for training. Beyond data availability, most existing protein-targeted methods rely on amino-acid identities or residue-specific features that have no direct counterparts in nucleic acids. Base stacking and the polyanionic backbone impose a different electrostatic and shape landscape. The backbone is also flexible, and its folding depends on ions. A representation built on residue identity therefore cannot capture these features. Generators that avoid residue identity, such as the residue-independent GraphBP and the density-conditioned ED2Mol, are the closest precedents, but neither supplies a representation that transfers a pocket-conditioned generator between the two chemistries.

Here we present Nucleic2smol, a Bayesian Flow Network (BFN) for pocket-conditioned three-dimensional molecular generation that integrates two transfer strategies (Fig. 1). First, Nucleic2smol uses atomic physicochemical descriptors shared by proteins and nucleic acids, including partial charge, hybridisation state, van der Waals radius and pharmacophore type, to establish a unified pocket representation. These descriptors capture local chemistry while the pocket encoder supplies target-specific geometry, so the representation does not depend on residue identity. This enables a shared generator to learn from abundant protein–ligand complexes and apply the learned pocket–ligand relationships to nucleic-acid targets. Second, Nucleic2smol learns ligand structural priors without requiring pocket–ligand complexes by pretraining on simulated electron-density maps from isolated molecules [16]. A frozen electron-density-conditioned teacher then transfers these priors to a pocket-conditioned student through alignment of predicted atomic coordinates and atom-type distributions, complemented by cross-view contrastive learning. The ligand density is available during training but is not required at inference, and transferring the weights alone is insufficient: the pretraining-only configuration produces conformations with widespread strain (Fig. 3). These strategies enable direct ligand generation from both nucleic-acid pockets and protein pockets by exploiting cross-target physicochemical and cross-modality structural information.

**Fig. 1.**
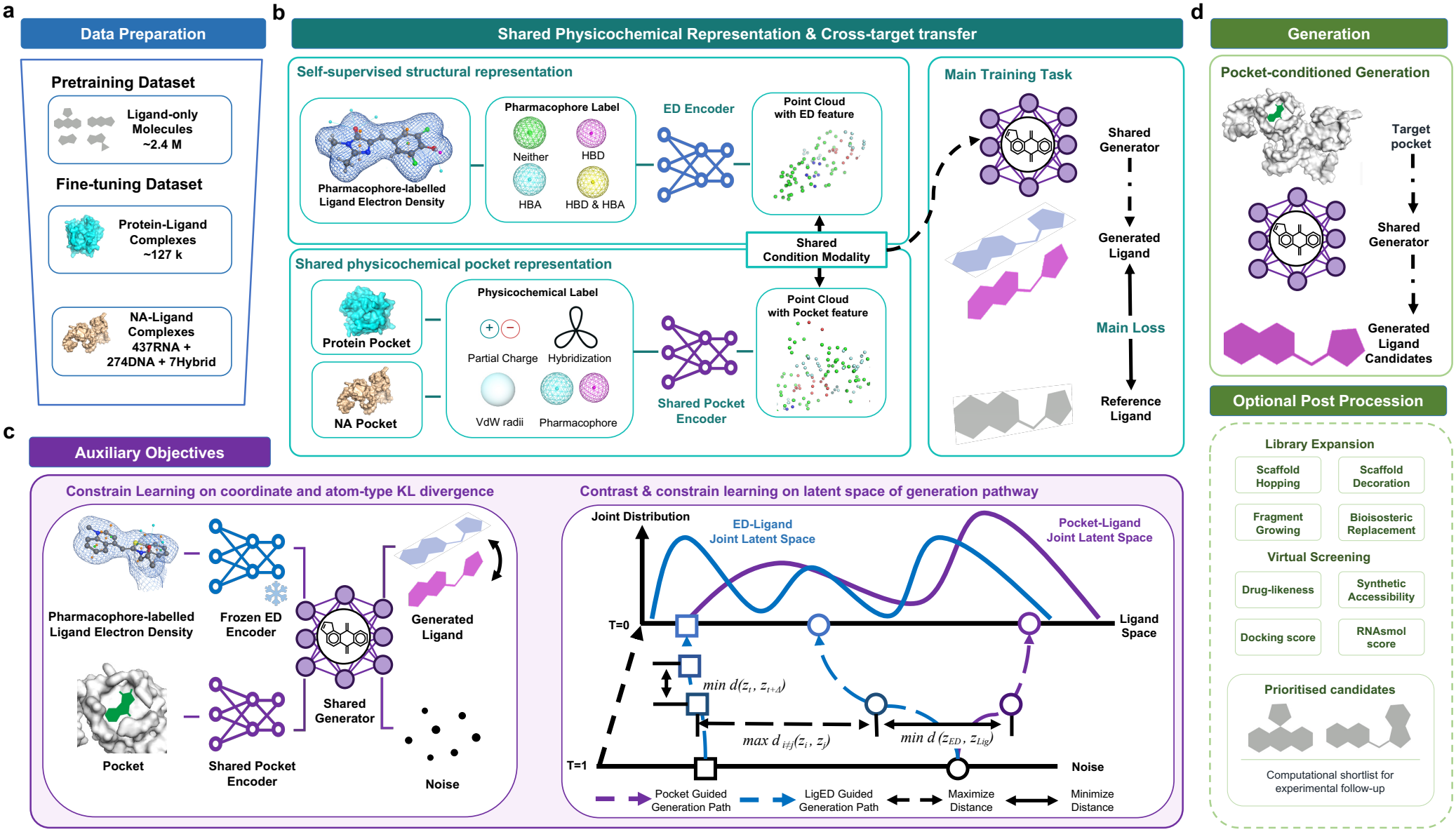
Workflow, training and candidate-prioritisation strategy of Nucleic2smol. **a**, Data preparation. Pretraining uses a ligand-only library (*∼*2.4 M molecules) represented as pharmacophore-labelled ligand electron-density (ED) maps. Fine-tuning uses protein–ligand (*∼*127 k) and nucleic-acid (NA)–ligand complexes (718 curated records: 437 RNA, 274 DNA and 7 hybrid by RCSB polymer annotation; 353 training and 365 validation). Counts are per curated complex record after sequence- and structure-similarity redundancy removal, not per PDB entry (Supplementary Table 6). b, Shared physicochemical representation and cross-target transfer. In the self-supervised structural representation, a four-class pharmacophore-labelled ligand ED map (neither, HBD only, HBA only, or both) is encoded into an ED point cloud. In the shared physicochemical pocket representation, protein or NA pockets are described by partial charge, hybridisation, van der Waals radii and pharmacophore label and encoded into a pocket point cloud. Both modalities feed a shared condition modality and a shared generator trained against the reference ligand. c, Auxiliary objectives. Constrained learning on the predicted outputs aligns the pocket-conditioned student with the frozen ED teacher on coordinates and atom-type distributions (KL divergence). Contrast and constraint learning act on the joint latent space of the generation pathway during ED pretraining (d(z_i_, z_i+Δ_) and d_iff_(z_i_, z_j_)) and across teacher and student views for the full model during fine-tuning (d(z_ED_, z_lig_)). d, Generation and optional post-processing. Conditioned on a target pocket, the shared generator samples ligand candidates. Library expansion (scaffold hopping and decoration, fragment growing, bioisosteric replacement) and virtual screening (drug-likeness, SA, docking score and RNAsmol score) prioritise candidates for experimental follow-up. Schematic time T runs opposite to sampling time t in Methods (T = 1 − t). LigED, ligand electron density; NA, nucleic acid; HBD and HBA, hydrogen-bond donor and acceptor; vdW, van der Waals. Nucleic2smol MolCRAFT Pocket2Mol ED2Mol DiffSBDD GraphBP FLAG

We evaluated Nucleic2smol against six established three-dimensional molecular generation models on RNA and protein benchmarks. Nucleic2smol achieved higher retrospective reference-ligand recovery on both benchmarks and retained 239 candidates across 17 of 27 evaluable RNA targets under stringent multi-objective screening, while maintaining competitive performance on protein pockets. To assess its practical utility, we established an integrated generation and screening workflow and applied it to two nucleic-acid targets. For the Clivia RNA aptamer, the workflow identified the most frequently generated scaffold (2,4-diphenylquinoline, AI-1), which displaced the bound dye in solution (DC_50_ 3.3 *µ*M) and reduced fluorescence in cells. For the KRAS promoter DNA G-quadruplex, it prioritised a bis-benzothiazole that reduced thioflavin T fluorescence in a concentration-dependent manner (DC_50_ 22.4 *µ*M) and lowered endogenous KRAS transcript levels in cells. These results show how structural knowledge from well-characterised domains can be repurposed to design and prioritise candidate molecules for target classes with little structural data.

## 1 Results

### 1.1 Nucleic2smol integrates cross-target knowledge transfer with ligand structural pretraining

Nucleic2smol is a pocket-conditioned three-dimensional molecular generator based on BFN (Fig. 1). To overcome the scarcity of nucleic-acid–ligand complexes, it combines two complementary knowledge-transfer strategies: a unified representation of protein and nucleic-acid pockets and ligand electron-density pretraining. The framework comprises two conditioning encoders and a shared generator that progressively predicts ligand atomic coordinates and types from noisy molecular states.

In the first stage, we pretrained the generator on simulated electron-density maps from approximately 2.4 million isolated ligands, represented as point clouds with hydrogen-bond donor and acceptor labels (Fig. 1a). A contrastive objective encourages consistent representations across neighbouring generative states. In the second stage, we encoded protein and nucleic-acid pockets with shared atomic physicochemical descriptors, including partial charge, hybridisation state, van der Waals radius and pharmacophore type (Fig. 1b). We then trained the model on 126,899 protein–ligand complexes and 353 nucleic-acid–ligand complexes, with 365 additional nucleic-acid records reserved for validation. To transfer the pretrained structural priors, a frozen electron-density-conditioned teacher guided the pocket-conditioned student through alignment of predicted atomic coordinates and atom-type distributions, together with cross-view contrastive learning (Fig. 1c).

At inference, Nucleic2smol generates three-dimensional ligand structures directly from a target protein or nucleic-acid pocket, without requiring electron-density information (Fig. 1d). We further expanded generated molecules through fragment-based modifications and prioritised them by multi-objective screening based on drug-likeness, synthetic accessibility, docking and nucleic-acid interaction scores. This workflow connects pocket-conditioned molecular generation with computational candidate selection for experimental follow-up.

### 1.2 Nucleic2smol outperforms six external generators on RNA

We evaluated Nucleic2smol on both RNA and protein molecule generation tasks using an RNA test set collected from SMRTNet [8] and the Directory of Useful Decoys, Enhanced (DUD-E) [17] protein benchmark. The SMRTNet test set comprises 37 RNA pocket–ligand systems, yielding 27 shared evaluable targets after validity filtering, while the DUD-E benchmark spans 101 protein targets. For the nucleic-acid dataset, nucleic-acid–ligand complexes from the PDB were clustered by pairwise pocket TM-score (at least 0.45 to every cluster member). Partitioning at the cluster level and removing clusters containing benchmark targets excluded all evaluation targets and structural neighbours from training and validation. In total, 718 records remained (437 RNA, 274 DNA and 7 hybrid by RCSB polymer annotation; 353 training and 365 validation). We compared Nucleic2smol against six structure-based generators, including MolCRAFT, Pocket2Mol, ED2Mol, DiffSBDD [5], GraphBP [18], and FLAG [19]. For a fair comparison across all methods, we generated 1,000 candidate molecules per target pocket and evaluated every model under the same docking, filtering, and evaluation pipeline (Methods).

On the SMRTNet test set, Nucleic2smol gave a more negative docking score, higher quantitative estimate of drug-likeness (QED), and a lower synthetic accessibility (SA) score than the baselines, whereas pose-relaxation root-mean-square deviation (RMSD) and surface efficiency index (SEI) were similar across methods (Fig. 2d; Extended Data Table 1). On the DUD-E protein benchmark, Nucleic2smol was competitive with protein-trained baselines across docking affinity, drug-likeness and conformational strain (Methods; Fig. 2a). Under the most stringent filtering criteria, Nucleic2smol retained 3,726 valid molecules across 83 targets, compared with 2,361 molecules across 64 targets for the strongest baseline, MolCRAFT (Methods).

**Fig. 2.**
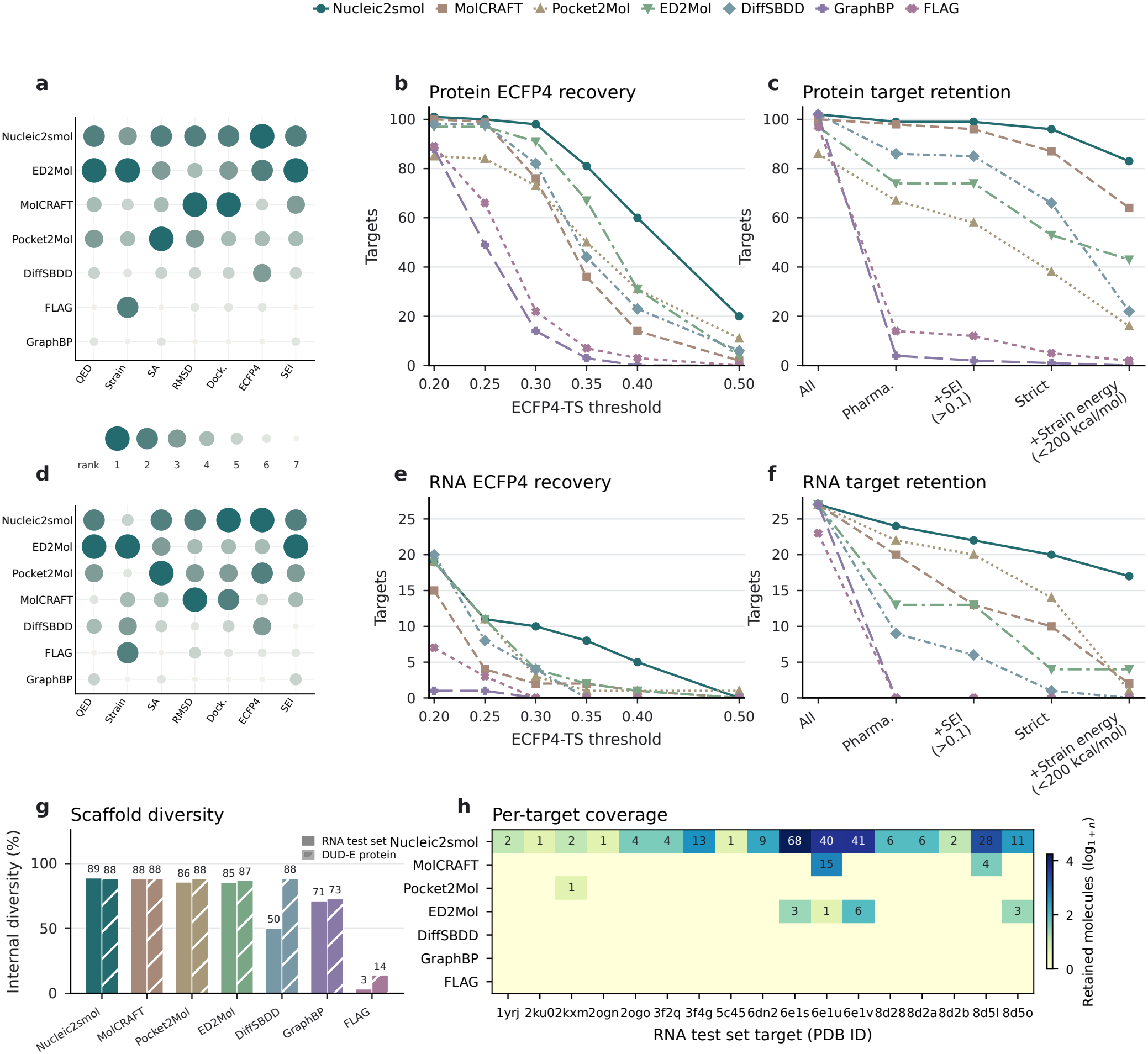
Paired benchmark evaluation on the DUD-E protein benchmark and the RNA test set (27 shared evaluable RNA targets). a, DUD-E method-by-metric rank grid across seven axes. Axes are Dock. (docking score), RMSD (after pose relaxation), QED, SA, SEI, ECFP4 and Strain (conformational strain energy). Bubble diameter and shade encode method rank on each axis from best (largest, darkest) to worst (smallest, palest) across Nucleic2smol and six external generators (MolCRAFT, Pocket2Mol, ED2Mol, DiffSBDD, GraphBP and FLAG). Axis definitions are in Methods, raw medians in Table 1 and normalised scores in Extended Data Table 9. b, DUD-E reference-ligand recovery over the fixed 101-target reference universe; missing valid output counts as unrecovered, as on the ECFP4 axis in panel a. c, DUD-E screening retention as absolute target counts over method-specific outputs (85–102 targets per method) across the four-tier cascade (Methods). d, RNA test-set method-by-metric rank grid corresponding to panel a. e,f, RNA test-set reference-ligand recovery (e) and screening retention (f) across the 27 shared evaluable targets. g, Internal scaffold diversity: unique Bemis–Murcko [20] scaffolds as a percentage of each method’s distinct generated molecules (solid bars, RNA test set; hatched bars, DUD-E). h, Per-target candidate coverage under the most stringent filter on the RNA test set (retained molecule counts on a logarithmic colour scale).

**Fig. 3.**
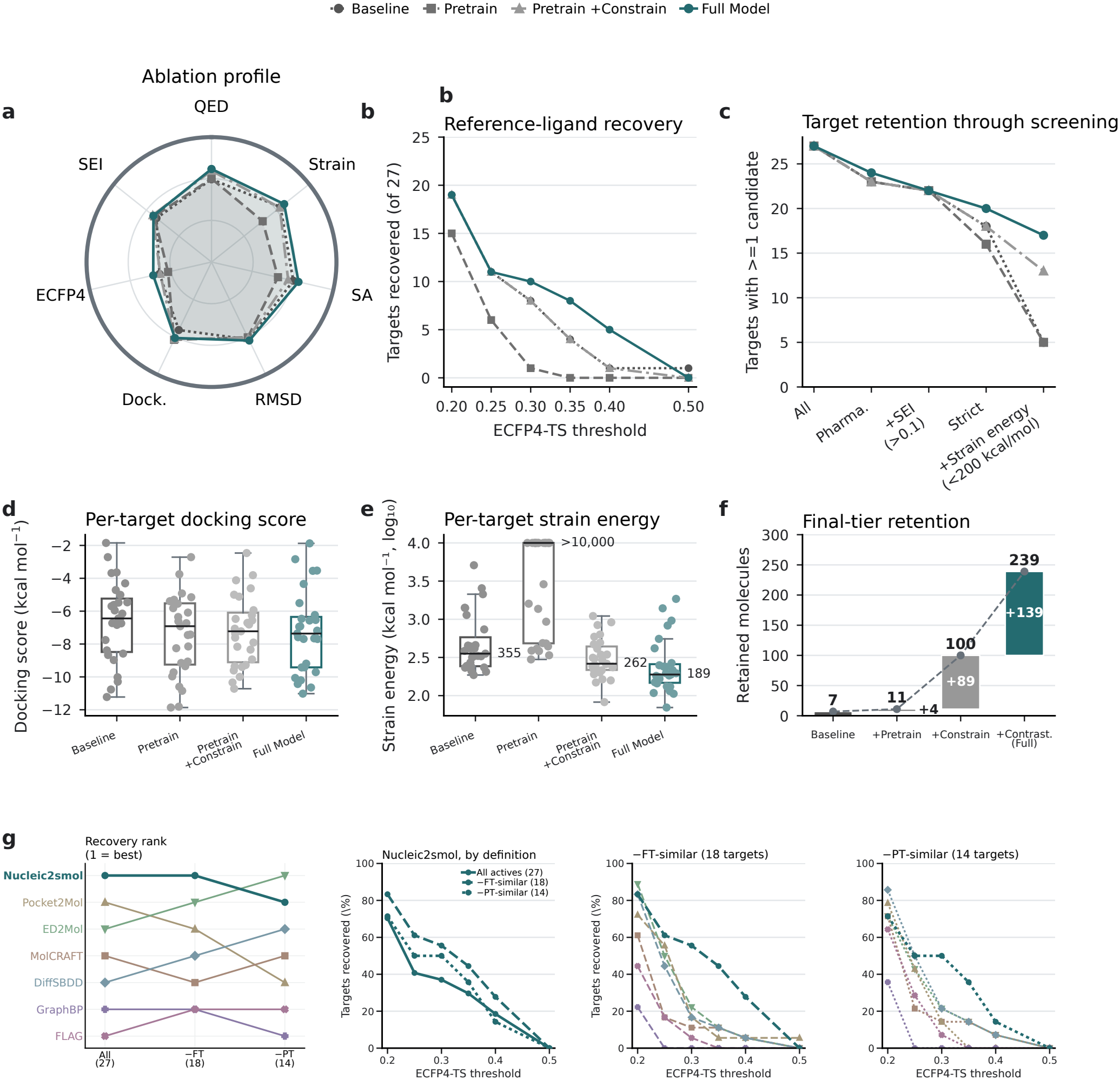
Comparison of Nucleic2smol training configurations on the RNA test set (four configurations, *n* = 27 targets per configuration). a, Ablation profile across the same seven metrics as Fig. 2d; a larger radial distance denotes better performance. Metrics are docking score, pose-relaxation RMSD, QED, SA and SEI as retention-curve integrals, plus conformational strain. ECFP4 recovery is shown as its raw area. b, Reference-ligand recovery: targets with at least one molecule reaching the ECFP4-Tanimoto similarity threshold. c, Targets with at least one retained molecule through the screening cascade. d, Per-target smina docking-score distributions. e, Per-target conformational strain energy (PoseCheck [35]) on a log_10_ scale; labels give the median of per-target medians in kcal mol*^−^*^1^, with medians at the 10^4^ bound labelled *>* 10, 000. f, Differences in retained molecule counts between successive configurations (waterfall); bars show incremental gain and the dashed line the cumulative total. g, ECFP4 recovery across similarity-filtered target subsets (four panels; Extended Data Table 2). The left panel gives the recovery rank of each method on the three target sets (all actives, 27; fine-tuning-similar actives removed, 18; pretraining-library-similar actives removed, 14), with method colours keyed on the left axis and vertical position giving the rank (1 = best). The next panel shows Nucleic2smol recovery curves on the same three target sets, and the right two panels show recovery curves of all seven methods on the fine-tuning-similar-removed and pretraining-similar-removed subsets (fraction of eligible targets with at least one molecule above the ECFP4-Tanimoto similarity threshold). For e, strain values above 10^4^ kcal mol*^−^*^1^ and failed evaluations were set to 10^4^ kcal mol*^−^*^1^; in d,e, boxes show the interquartile range, centre lines medians and points target-level medians.

**Table 1.** Metric values for the DUD-E protein benchmark, the RNA test set and the four Nucleic2smol training configurations. Dock., smina docking score (kcal mol*^−^*^1^); RMSD (Å) after pose relaxation; QED; SA; SEI (*−*docking score / TPSA); Strain, conformational strain energy (kcal mol^−1^, scientific notation above 10^3^); ECFP4 rec., observed recovery on the ECFP4-Tanimoto axis over the fixed 101-target DUD-E and 27-target RNA universes, with missing output scored as zero (Extended Data Table 2 uses the 84-target DUD-E set). Values are pooled medians over all of a method’s molecules. For Strain, values above 10^4^ kcal mol^−1^ and unevaluable geometries are set to 10^4^ kcal mol^−1^ before taking the median; medians reaching this bound are reported as > 10^4^ kcal mol^−1^. Parenthetical values give the percentage of molecules with a successfully evaluated strain at or below this bound. Bold marks the best value in each benchmark group and underline the second best; better is lower for Dock., RMSD, SA and Strain, and higher for QED, SEI and Rec. The Top-2 column counts how many of the seven metrics a method ranks first or second on within its group; it uses the same emphasis and orders the rows. Uncapped values are in Extended Data Table 5; success and pass-rate coverage are in Extended Data Table 9.

| **Method** | **Dock.** | **RMSD** | **QED** | **SA** | **SEI** | **Strain** | **Rec.** | **Top-2** ↑ |
|---|---|---|---|---|---|---|---|---|
| *DUD-E protein benchmark* |  |  |  |  |  |  |  |  |
| Nucleic2smol | −8.19 | 0.87 | 0.647 | 3.14 | 0.114 | 130 (95%) | **0.656** | **5/7** |
| ED2Mol | −6.06 | 1.87 | **0.736** | 3.04 | **0.128** | **26** (97%) | 0.482 | **5/7** |
| MolCRAFT | **−9.86** | **0.38** | 0.527 | 4.11 | 0.106 | 259 (93%) | 0.331 | 2/7 |
| Pocket2Mol | −5.89 | 1.47 | 0.565 | **3.00** | 0.092 | 218 (97%) | 0.417 | 1/7 |
| FLAG | −3.86 | 3.25 | 0.400 | 6.57 | 0.043 | 30 (96%) | 0.142 | 1/7 |
| DiffSBDD | −5.47 | 2.79 | 0.493 | 5.67 | 0.057 | 337 (82%) | 0.457 | 0/7 |
| GraphBP | −1.33 | 4.45 | 0.481 | 6.37 | 0.014 | > 10<sup>4</sup> (29%) | 0.093 | 0/7 |
| *RNA test set* |  |  |  |  |  |  |  |  |
| Nucleic2smol | **−7.27** | 1.12 | 0.641 | 3.53 | 0.103 | 220 (92%) | **0.218** | **5/7** |
| ED2Mol | −5.16 | 1.62 | **0.699** | **2.85** | **0.116** | 24 (98%) | 0.077 | 4/7 |
| MolCRAFT | −6.91 | **0.39** | 0.421 | 3.84 | 0.062 | 125 (97%) | 0.059 | 2/7 |
| Pocket2Mol | −5.86 | 1.32 | 0.554 | 2.94 | 0.070 | 380 (71%) | 0.080 | 2/7 |
| FLAG | −3.52 | 3.10 | 0.377 | 6.54 | 0.044 | **9** (95%) | 0.015 | 1/7 |
| DiffSBDD | −2.95 | 4.36 | 0.458 | 5.57 | 0.038 | 49 (94%) | 0.080 | 0/7 |
| GraphBP | −2.37 | 4.33 | 0.460 | 6.42 | 0.045 | > 10<sup>4</sup> (35%) | 0.004 | 0/7 |
| *RNA test set, four Nucleic2smol configurations* |  |  |  |  |  |  |  |  |
| Nucleic2smol | **−7.27** | 1.12 | **0.641** | **3.53** | 0.103 | **220** (92%) | **0.218** | **7/7** |
| Pretrain+Constrain | −7.21 | 1.26 | 0.619 | 4.35 | **0.104** | 290 (84%) | 0.132 | 4/7 |
| Baseline | −6.03 | **1.09** | 0.484 | 3.86 | 0.078 | 380 (91%) | 0.141 | 3/7 |
| Pretrain Only | −7.19 | 1.32 | 0.509 | 5.11 | 0.096 | > 10<sup>4</sup> (46%) | 0.035 | 0/7 |

To evaluate chemical space recovery, we calculated target-level recovery using extended-connectivity fingerprint Tanimoto similarity at a radius of two bonds (ECFP4-TS), defined as the fraction of targets for which the maximum similarity between generated molecules and known RNA actives exceeds a given threshold, averaged across the threshold window (see Eq. 10 in Methods). Across the entire threshold range, Nucleic2smol achieved higher target recovery than every protein-trained baseline (Methods; Fig. 2e).

To distinguish genuine chemical generalisation from training-set memorisation, chemical overlap with the fine-tuning and pretraining partitions was audited for its effect on target recovery. Exact matches between generated molecules and fine-tuning ligands were rare across both benchmarks, whereas structural similarity to the large-scale ligand-only pretraining library was higher (Supplementary Table 1). Excluding exact fine-tuning matches had negligible impact on recovery, and removing targets whose known actives resemble the fine-tuning set still left Nucleic2smol leading on both benchmarks. Removing targets whose actives overlap with the pretraining library, however, reduced recovery from 0.68 to 0.24 on DUD-E and from 0.218 to 0.053 on RNA (two-sided Wilcoxon signed-rank tests; Methods), shifting Nucleic2smol behind ED2Mol on RNA and DiffSBDD on DUD-E. Across the three pretrained configurations, the full model exhibited the steepest decline on this matched subset (Fig. 3g; Extended Data Tables 2 and 3; Supplementary Note 1), indicating that its performance advantage depends mainly on broad chemical priors acquired during pretraining. Deduplicating actives by structure identifier preserved the same ranking trends (Supplementary Table 2).

We further evaluated the practical hit-finding utility of the generated libraries under a four-tier virtual-screening cascade integrating docking score, drug-likeness, synthetic accessibility, surface efficiency, and conformational strain (thresholds detailed in Methods; Fig. 2f). Across every screening tier, Nucleic2smol consistently achieved the highest retention in both molecule counts and target coverage, exhibiting the widest margin over baselines under simultaneous constraints on several properties. Even at the most stringent tier, Nucleic2smol retained 239 high-confidence candidates spanning 17 of the 27 evaluable RNA targets (0.68% of 35,358 valid generations, with ten targets yielding no hits). Single-metric strengths among baselines failed to translate into multi-objective survival: although MolCRAFT excelled in docking score and pose-relaxation RMSD, and ED2Mol in QED and strain, they retained only 19 molecules across 2 targets and 13 across 4 targets under the strictest tier, while Pocket2Mol retained a single molecule across one target. Among molecules passing the SEI gate, Nucleic2smol spanned 5,671 unique Bemis–Murcko scaffolds [20] on the RNA test set and 24,270 on DUD-E, representing 8.1-fold and 2.9-fold increases over the top baselines (Pocket2Mol, 700; MolCRAFT, 8,316; Fig. 2g; Extended Data Table 4). However, this apparent scaffold advantage vanished on RNA and reversed on DUD-E when evaluated at matched library sizes (Supplementary Table 3), demonstrating that raw scaffold counts primarily reflect the higher multi-objective screening yield, not higher intrinsic per-molecule chemical diversity.

### 1.3 Ablation analysis shows auxiliary objectives improve distinct aspects of generation quality

We compared four configurations on the SMRTNet RNA test set, forming a ladder across the auxiliary objectives. The baseline used the same architecture with only the primary Bayesian-flow losses active. Pretrain-Only started from the pretrained weights without a teacher checkpoint, so neither alignment nor contrastive learning was applied. Pretrain+Constrain added alignment between the electron-density teacher and the pocket-conditioned student. And the full model added the cross-view contrastive loss on top of that alignment.

The ladder isolates the contribution of electron-density pretraining, the second transfer strategy. The residue-randomisation experiment shows that residue identity is the pocket feature that transfers least from proteins to nucleic acids (Extended Data Fig. 1).

Pretrain-Only showed the largest change in docking score relative to the baseline (mean of per-target means, −6.559 to −7.456 kcal mol*^−^*^1^; Extended Data Table 1) but at a cost in conformational plausibility: its strain energies were higher than those of the other configurations (Methods; Fig. 3e), with 48.5% of molecules above the 10^4^ kcal mol*^−^*^1^ censoring bound, against none for ED2Mol and 7.7–14.9% for the other configurations (Extended Data Table 5). The high strain was widespread. Pretrain+Constrain reduced strain while largely retaining the docking gain, and SA score and QED recovered towards the full model (Fig. 3a).

Among the four configurations, the full model had the most favourable overall property profile (Fig. 3a). Final-tier retention rose from 7 molecules across 5 targets for the baseline to 11 across 5 for Pretrain-Only, 100 across 13 for Pretrain+Constrain and 239 across 17 for the full model (Fig. 3f). The three steps added 4, 89 and 139 retained molecules. Each auxiliary objective increased the number of candidates that survived the final tier.

### 1.4 Dominant generated scaffold in the Clivia aptamer pocket is validated experimentally

Fluorogenic RNA aptamers such as Clivia bind small-molecule dyes that become fluorescent in the bound state, making the dye-occupied site a defined pocket for structure-based design. We collected the seven Clivia structures in the PDB (8HZD, 8HZE, 8HZF, 8HZJ, 8HZK, 8HZL and 8HZM), extracted ligand-defined pockets around every crystallographically independent dye (18 pockets) and superposed them: 14 of the 16 comparable pockets formed a single site (C4*^′^*/P RMSD 0.22–0.81 Å, median 0.53 Å) occupied by all four chemically distinct dyes (Fig. 4a). Generation used the representative pocket formed around molecule 109 of chain A in 8HZE (8HZE_A109; Methods).

**Fig. 4.**
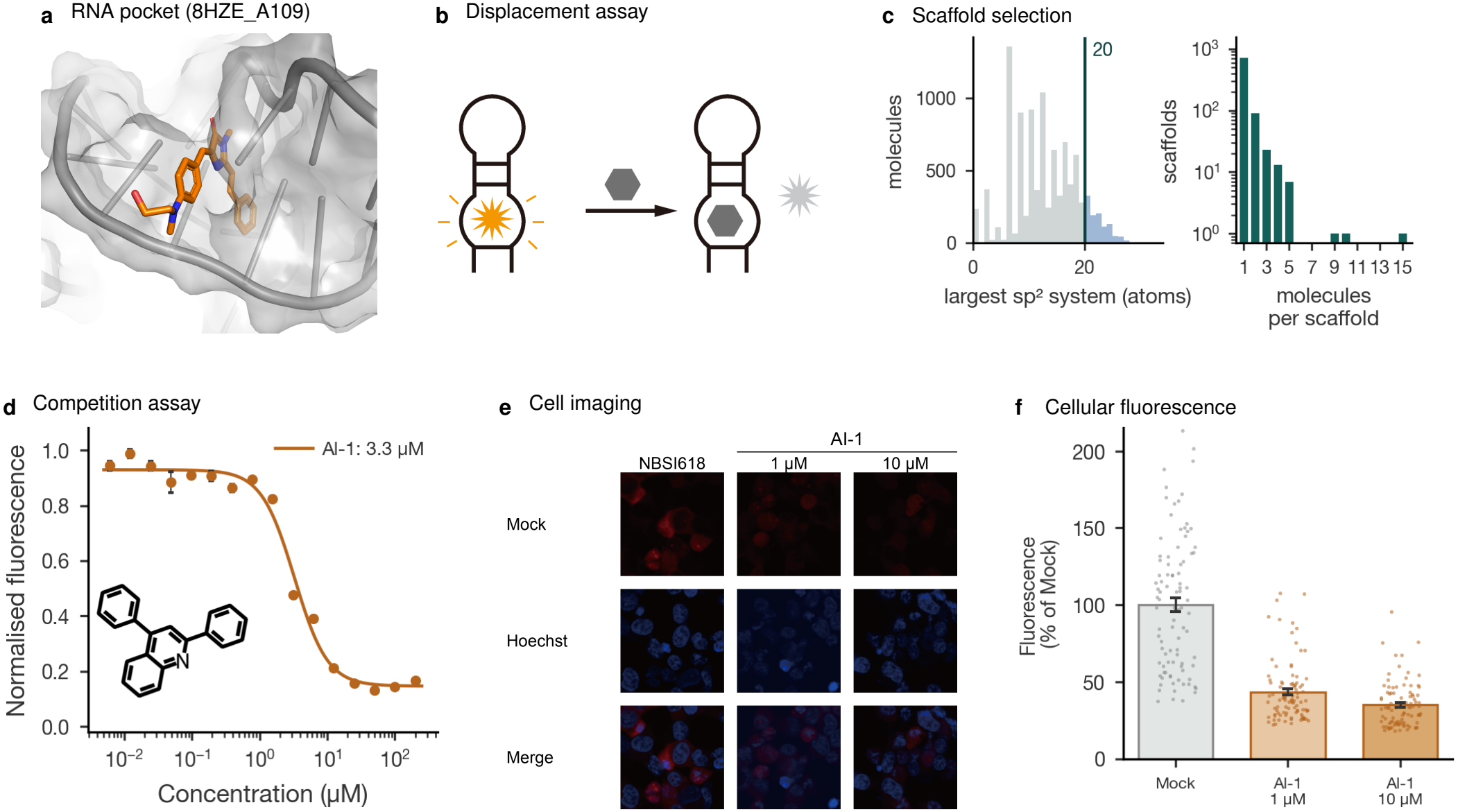
Structure-based generative design of fluorogenic ligands for the Clivia aptamer. **a**, The representative pocket (8HZE_A109) with the crystal dye NI4; RNA is shown as a cartoon with a semi-transparent molecular surface and the ligand as sticks. **b**, Design of the displacement assay: the Clivia aptamer (hairpin outline) carries a bound fluorogenic dye (orange star); AI-1 (grey hexagon) competes for the pocket, and the released dye (faded star) no longer fluoresces. **c**, Scaffold selection. Left: distribution of the largest sp^2^-connected system in the 9,880 closed-shell, neutral generated molecules (grey, below the 20-atom cut; blue, at or above it). Right: scaffold repetition among the 1,080 retained molecules (846 Bemis–Murcko scaffolds), most of which occur once; the 2,4-diphenylquinoline core occurs 15 times, more often than any other. **d**, Competition dose–response for AI-1 (*n* = 16 wells; points, mean ± standard deviation (SD); line, four-parameter logistic fit); inset, chemical structure of the tested scaffold (2,4-diphenylquinoline, designated AI-1). e, Representative confocal images of Clivia-aptamer-expressing cells treated with AI-1 (NBSI618 channel, Hoechst nuclear stain, merge); Mock, untreated. f, Quantification of cellular fluorescence from e (93 cells per condition; bars, mean; error bars, SEM; dots, individual cells; percentage of the Mock mean).

Conditioning Nucleic2smol on this pocket produced 10,000 molecules in 100 sampling steps, and bond perception with OpenBabel followed by valence and sanitisation filtering left 9,880 closed-shell, neutral molecules. We kept molecules with an extended sp^2^ system (at least 20 atoms, the value measured for the four Clivia crystal dyes NI4, O2I, NJL and O00) (Fig. 4b). This left 1,080 molecules and 846 Bemis–Murcko scaffolds. Most scaffolds appeared once or twice, whereas the 2,4-diphenylquinoline core appeared 15 times, more often than any other; we obtained that scaffold and tested it directly (Fig. 4c).

We synthesised the selected 2,4-diphenylquinoline scaffold (AI-1; Methods) and tested it in a solution fluorescence competition assay against the fluorogenic dye NBSI618 by titrating small aliquots of AI-1 stock solution into preformed complexes of NBSI618 (200 nM) and the Clivia aptamer (100 nM). Fluorescence intensity recorded at excitation and emission wavelengths of 510 and 618 nm decreased with concentration and was fitted with a four-parameter logistic model, giving a half-maximal displacement concentration (DC_50_) of 3.29 *µ*M (*n* = 16 wells; Fig. 4d). To evaluate activity in living cells, we transfected HEK293T cells with a Clivia-expressing plasmid and co-incubated them with Hoechst 33342 (1 *µ*g ml*^−^*^1^) and NBSI618 (0.1 *µ*M) for 20 min before adding AI-1 at 1 *µ*M or 10 *µ*M; we then imaged cellular fluorescence by spinning-disk confocal microscopy (37 *^◦^*C, 5% CO_2_; 561 nm excitation, 640 nm emission) and quantified in Fiji. Relative to untreated cells (Mock, 100%), fluorescence fell to 43.4% ± 2.1% at 1 *µ*M and 34.9% ± 1.5% at 10 *µ*M (mean ± standard error of the mean (SEM) over 93 cells per condition from a single representative experiment; Welch *t*-test versus Mock, Holm-corrected, both *P <* 10*^−^*^4^; Fig. 4e,f). Generation, filtering and scaffold counting therefore identified a scaffold that displaced the Clivia dye in solution and in cells.

### 1.5 Experimental validation of ligand candidates virtually screened for KRAS promoter G-quadruplex

We applied the workflow to the KRAS promoter G-quadruplex (Fig. 5a; Methods). Library expansion and multi-objective scoring narrowed the 10,077 unique molecules generated for the site of BER molecule 102 (BER102) to 293 Tier-1 candidates (selection rule in Methods), of which 34 had PubChem records and 14 were vendor-listed (Fig. 5b–f).

**Fig. 5.**
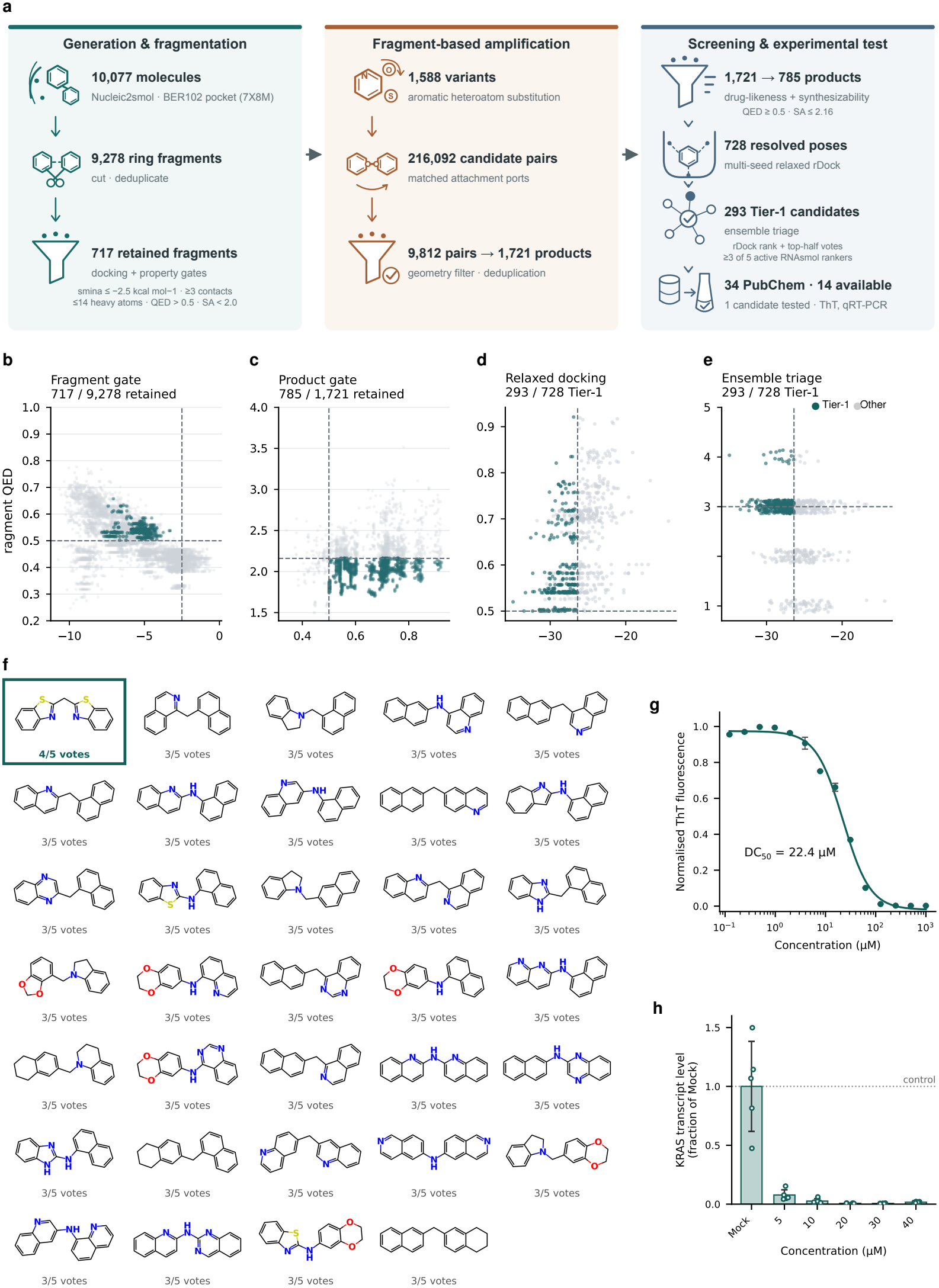
Experimental assessment of a Nucleic2smol-derived ligand candidate for the KRAS promoter G-quadruplex. **a**, Nucleic2smol generation at the BER102 site (7X8M), post-processing, candidate prioritisation and experimental testing. **b**, Fragment gate: smina score versus QED across pooled ring fragments (dashed lines: −2.5 kcal mol^−1^ and QED = 0.5; additional gates in Methods). c, Product gate: QED versus SA across assembled products (dashed lines: QED = 0.5 and SA = 2.16). Teal denotes retained molecules in b,c. d, Relaxed rDock score versus QED across dock-resolved products; Tier-1 candidates are teal and others grey. Dashed lines mark the rDock median and QED = 0.5. e, RNAsmol votes versus rDock score; the dashed line marks three votes and vertical jitter is used. f, PubChem-recorded Tier-1 candidates ordered by votes (descending), rDock (ascending) and CID, drawn at uniform bond length and labelled with their vote count out of five. The framed structure is candidate 01 (CID 74755, four votes), which was tested experimentally; the others have three votes. g, ThT fluorescence response for candidate 01 with a four-parameter logistic fit; points and error bars show means and SDs from three independent measurements per concentration. h, KRAS transcript level measured by quantitative reverse-transcription PCR after treatment with the indicated concentrations of candidate 01, with GAPDH as internal reference. Data represent two independent experiments, each with three biological replicates measured in triplicate and normalised to the untreated control (bars, mean; error bars, SD; open circles, individual measurements; dotted line, untreated control).

The top-ranked Tier-1 candidate, 2,2*^′^*-methylenebis(benzothiazole) (candidate 01 in Fig. 5f; PubChem compound identifier (CID) 74755, earning four of five RNAsmol votes), was purchased commercially after structural verification and tested experimentally (Supplementary Note 2). In a solution thioflavin T (ThT) fluorescence competition assay (Methods), aliquots of candidate 01 were added to ThT (200 nM) and annealed KRAS promoter G-quadruplex (100 nM in 10 mM Tris–HCl, 100 mM KCl, pH 7.4), with buffer-only and buffer-plus-dye controls. Fluorescence at 425/490 nm excitation/emission (5 nm slits; three independent measurements per concentration) decreased in a concentration-dependent manner, and a four-parameter logistic fit gave a half-maximal displacement concentration (DC_50_) of 22.4 *µ*M (Fig. 5h). In A549 cells (2 × 10^5^ cells per well, 24 h adherence) treated with candidate 01 for 8 h in two independent experiments, each with three biological replicates measured in triplicate, SYBR Green reverse-transcription quantitative PCR (RT-qPCR) showed a dose-dependent reduction of the KRAS transcript relative to GAPDH, normalised to the untreated control (two independent experiments, three biological replicates each, measured in triplicate; Fig. 5i). Generation followed by post-processing therefore narrowed the 10,077-molecule library to a set of vendor-listed candidates and prioritised one for experimental evaluation.

## 2 Discussion

Nucleic2smol extends pocket-conditioned molecular generation to nucleic acids by pairing a shared physicochemical pocket representation with electron-density pretraining. During pretraining, the conditioning signal is simulated electron density, a volumetric representation computed from ligand structures. This representation retains the local interaction information of an all-atom point cloud together with the global shape constraint that underlies shape-based drug design. Distilling it through a frozen teacher provides the pocket-conditioned student with a prior that encodes both shape and local interactions, without requiring nucleic-acid pocket–ligand complexes at the pretraining stage. Ablation experiments attribute part of the performance gain to the transferred prior and show that converting that prior into usable candidates requires reconciliation with pocket conditioning, where alignment and cross-view contrastive learning address distinct aspects. On the RNA benchmark, Nucleic2smol outperformed six external generators and retained 239 candidates across 17 of 27 evaluable RNA targets. Both prioritised compounds were assessed experimentally.

Several limitations follow from these analyses. Nucleic2smol derives its electron-density prior from simulated maps calculated at 3.5 Å resolution. Maps simulated from static ligand conformations resolve atomic envelopes precisely but do not represent the conformational heterogeneity of macromolecular complexes. Experimental electron density, including lower-resolution maps, may better reflect the dynamic environment in which ligands are recognised. The chemical-overlap analysis indicates that generated molecules may still fall within the chemical space seen during pretraining, so larger electron-density pretraining datasets are needed. Target specificity remains outside the current training objective. As with existing structure-based generative models, Nucleic2smol applies no objective that enforces discrimination between distinct pockets. Its advantage lies in retrospective reference-ligand recovery and multi-objective screening retention, not in separating closely related targets.

Addressing these limitations requires a large-scale dataset of simulated RNA–ligand complexes comparable to CrossDocked2020 [14], whose standardised training space drove rapid progress in protein pocket-conditioned generation. Such a resource would provide the structural coverage needed to train and benchmark RNA-specific generative models directly, reducing reliance on transfer from protein data. It would also allow differences in pocket geometry, interaction patterns and ligand chemistry between RNA–ligand and protein–ligand complexes to be quantified.

## 3 Methods

### 3.1 Model

#### 3.1.1 Problem setup and notation

We formulate three-dimensional ligand generation as a BFN over continuous atomic coordinates and discrete atom types. A ligand *L* = (*X, V*) consists of *n* heavy atoms with coordinates *X* ∈ R*^n×^*^3^ and discrete types *V* drawn from *K* = 13 element-and-aromaticity classes: H, C, C (aromatic), N, N (aromatic), O, O (aromatic), F, P, P (aromatic), S, S (aromatic) and Cl. At continuous flow time *t* ∈ (0, 1), the Bayesian-flow state consists of a coordinate belief mean *µ_t_* ∈ R*^n×^*^3^ and a categorical atom-type belief *θ_t_* ∈ R*^n×K^*. Generation is conditioned on a structural context C ∈ {*E, P* }, where *E* is an electron-density point cloud used during pretraining and by the frozen teacher, and *P* is a binding-pocket point cloud used during fine-tuning and inference. Given (*µ_t_, θ_t_, t,* C), a neural network *f_ϕ_* predicts a coordinate residual *ɛ*^ ∈ R*^n×^*^3^ together with a clean atom-type probability distribution *p*^_0_ ∈ [0, 1]*^n×K^* via a softmax over the *K* classes. Clean coordinates are reconstructed as 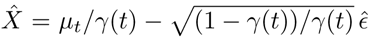, with 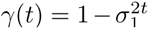 and *σ*_1_ = 0.03. The coordinate output distribution is a Dirac delta centred at *X*^^^, and discrete atom types are decoded from *p*^_0_. Full notation is listed in Supplementary Table 4.

#### 3.1.2 Input representations

To process both conditioning modalities with a single shared graph transformer, we pass each modality through its own input projection before concatenating it with the ligand atom tokens. For the binding-pocket point cloud *P* , we retain every macromolecular residue that has at least one atom within 12 Å of the reference ligand and discard water molecules and non-nucleotide, non-amino-acid, non-ion hetero groups.

During fine-tuning, pockets are cropped to atoms within 12 Å of the ligand centroid and coordinates are scaled by a factor of two before entering the network; the two case studies use the pocket definitions described in their protocol sections. Each pocket atom is described by an 11-dimensional feature vector combining eight RDKit pharmacophore-family binary indicators (Acceptor, Donor, Aromatic, Hydrophobe, LumpedHydrophobe, NegIonizable, PosIonizable and ZnBinder), the atomic hybridisation state, exp(Gasteiger partial charge) and the van der Waals radius. For the electron-density point cloud *E*, we compute a 3.5 Å map with cctbx and sample points from high-density regions, labelling each point with one of four hydrogen-bond classes (neither, donor only, acceptor only or both). Each ligand atom token concatenates its *K*-class type belief *θ_t_*, hybridisation state and aromaticity flag, embedded jointly with the flow-time embedding of *t*.

#### 3.1.3 Network architecture

The shared generator *f_ϕ_* is an SE(3)-equivariant graph transformer operating on the union of conditioning and ligand tokens. At inference, the electron-density branch is left empty so that generation depends on the pocket alone; the density branch is used only during pretraining and by the frozen teacher. All tokens are linked in a single directed *k*-nearest-neighbour graph (*k* = 32) whose edges take one of four types depending on whether the source and target nodes belong to the ligand or the context, with interatomic distances expanded over 20 Gaussian radial-basis functions. The backbone has nine layers, 16 attention heads and 128 hidden channels, updating scalar features and 3D coordinates through coupled X2H and H2X attention layers (forward-pass details in Supplementary Note 3).

#### 3.1.4 Training objectives

The primary Bayesian-flow objective trains the network to recover clean coordinates and atom types from noisy states sampled uniformly over *t* ∼ U(0, 1). The coordinate loss is

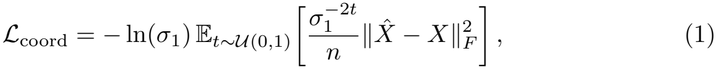

and the atom-type loss is

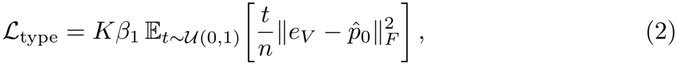

where E denotes expectation, ||·|| *_F_* is the Frobenius norm, *β*_1_ = 1.5 and *e_V_* ∈ {0, 1}*^n×K^* is the one-hot encoding of the true atom types *V* ; both terms are averaged over the *n* heavy atoms. Pretraining follows the ED2Mol setup under this primary objective with electron-density conditioning *E*.

During pocket-conditioned fine-tuning, we transfer the pretrained ligand prior from a frozen electron-density teacher to the pocket-conditioned student. The teacher shares the same architecture, is initialised from the pretraining checkpoint and is kept frozen. Both networks see the same noisy state (*µ_t_, θ_t_*) and flow time *t*, with the teacher conditioned on *E* and the student on *P* . With 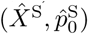 and 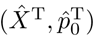 denoting the student and teacher predictions, the per-molecule alignment loss sums the mean squared coordinate displacement and the symmetric Kullback–Leibler divergence *D*_KL_ over atom types:

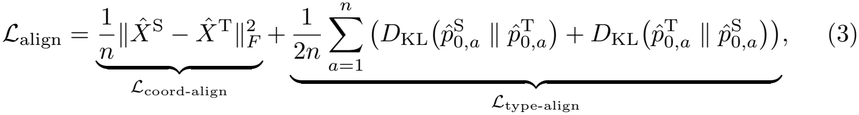

where *a* indexes the *n* heavy atoms and 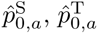 are the per-atom type distributions.

We also align molecule-level representations across the two modalities using a contrastive loss. Atom features are pooled by attention into a single vector per molecule, passed through a shared projection head and *ℓ*_2_-normalised. A symmetric InfoNCE loss L_contrastive_ treats the student and teacher views of the same molecule as the positive pair and all other molecules in the mini-batch as negatives. Because predictions at early flow times are noisy, both auxiliary terms are gated by a sigmoid weight *g*(*t*) = (1 + exp(−10(*t* − 0.5)))*^−^*^1^ averaged across the mini-batch, 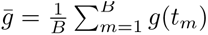, where *B* is the batch size and *t_m_* is the flow time sampled for molecule *m*. The total fine-tuning loss is

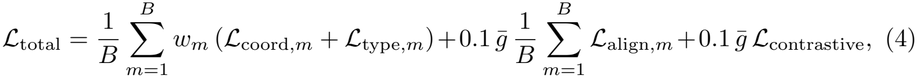

where *w_m_* is the per-molecule loss weight and L_coord*,m*_, L_type*,m*_ and L_align*,m*_ are evaluated at *t_m_* for record *m*.

The four ablation configurations differ only in initialisation and in which auxiliary terms are active: the baseline uses the primary loss alone; Pretrain-Only starts from the pretrained checkpoint without a teacher; Pretrain+Constrain adds L_align_; and the full model enables both L_align_ and L_contrastive_. For the full model, we use the Muon optimiser [21] (learning rate 10*^−^*^5^, weight decay 0.01) with a 4,900-step linear warmup, a validation-loss plateau scheduler (factor 0.8, patience 50, minimum learning rate 10*^−^*^6^), gradient clipping at 8.0, batch size *B* = 20, nucleic-acid loss weight *w_m_* = 10 (*w_m_* = 1 for proteins) and random seed 1234. The baseline and ablation models use *w_m_* = 5, *B* = 8 and gradient clipping at 2.0 (Supplementary Note 4). All hyperparameters are listed in Extended Data Table 6.

#### 3.1.5 Sampling

Before sampling, we draw the heavy-atom count *n* from a piecewise-Gaussian distribution conditioned on the pocket cavity volume, using separate per-bin means and standard deviations compiled from PDB protein–ligand and RNA–ligand complexes (Supplementary Note 5) and clamping each draw within 1.5 standard deviations of its bin mean. Reverse generation runs for *N* = 100 steps from *µ*_0_ = **0** and uniform type belief *θ*_0_ = 1*/K* (Supplementary Algorithm 1). At each step *s* ∈ {1*, . . . , N* }, the state is updated in closed form from the network predictions *X̂* and *p̂*_0_ with fresh Gaussian noise, using accuracy increments 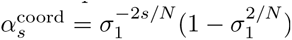 for coordinates and 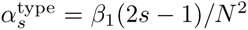 for atom types. Run-to-run variation comes from the random seed (1234) and the sampled atom count *n*. All benchmark and case-study runs use unconstrained generation from the target pocket, though fixed substructures can also be held in place with per-atom masks (Supplementary Note 6).

### 3.2 Case-study protocols

#### 3.2.1 Clivia aptamer case study: pockets, scaffold selection and assays

##### Pocket definition

We extracted dye-defined pockets around every crystallographically independent Clivia dye in 8HZD, 8HZE, 8HZF, 8HZJ, 8HZK, 8HZL and 8HZM, keeping all nucleotides with any atom within 14 Å of the ligand and superposing the pockets on nucleotide C4*^′^* and phosphate atoms.

##### Scaffold selection

The 10,000 molecules sampled for the 8HZE_A109 pocket (100 reverse steps) were reconstructed with OpenBabel and filtered to closed-shell, neutral structures. Keeping only molecules whose largest sp^2^-connected component spans at least 20 atoms (the size observed across all four Clivia crystal dyes: NI4, O2I, NJL and O00) left 1,080 molecules. Ranking their Bemis–Murcko scaffolds by frequency placed 2,4-diphenylquinoline (designated AI-1; 15 occurrences) at the top, and we selected this scaffold directly for experimental testing.

##### Synthesis of the Clivia scaffold

The tested scaffold, 2,4-diphenylquinoline (AI-1), was prepared by a one-pot three-component reaction. 2-Aminobenzophenone (197 mg, 1 mmol) in 1,2-dichloroethane (5 ml) was treated with phenylacetylene (0.166 ml, 1.5 mmol), aniline (0.182 ml, 2.0 mmol) and AgOTf (6.4 mg, 5 mol%, 0.05 M in THF) at 80 *^◦^*C for 3 h in air. The product was purified by silica-gel chromatography (petroleum ether/ethyl acetate, 10:1) and obtained as a yellow solid in 86.4% yield. NMR spectra were recorded on a 500-MHz Bruker DMX-500 spectrometer in DMSO-*d*_6_; the procedures and the ^1^H and ^13^C data are given in Supplementary Note 7.

##### Competition assays

Four-parameter logistic fits were computed for AI-1 (*n* = 16 wells). For fluorescence displacement assays, small aliquots of a stock solution of candidate 01 or AI-1 were added to a solution containing ThT (200 nM) and the KRAS G-quadruplex (100 nM), or NBSI618 (200 nM) and the Clivia aptamer (100 nM). Fluorescence changes were recorded at excitation/emission wavelengths of 425/490 nm for the ThT–KRAS complex and of 510/618 nm for the NBSI618–Clivia complex. The half-maximal displacement concentration (DC_50_ for AI-1 and candidate 01) was obtained by fitting the dose–response data to a four-parameter logistic model in GraphPad Prism 9.

##### RNA imaging

To validate the effect of AI-1 in living cells, a plasmid expressing Clivia was transfected into HEK293T cells. Cells were co-incubated with Hoechst 33342 (1 *µ*g ml*^−^*^1^) and NBSI618 (0.1 *µ*M); after 20 min, AI-1 was added at 1 *µ*M or 10 *µ*M. A 561 nm laser was used and the change in fluorescence intensity at 640 nm was recorded. All imaging used an Olympus SpinSR10 spinning-disk confocal microscope with a live-cell module (37 *^◦^*C, 5% CO_2_), a 20× objective and a Photometrics Prime BSI camera. Images were processed in Fiji, cell brightness was quantified in Fiji and statistics were computed in GraphPad Prism. In each condition, 93 cells were quantified from a single representative experiment; bars show the mean and error bars the SEM, and comparisons against the untreated control used Welch *t*-tests with Holm correction.

#### 3.2.2 Post-processing for the KRAS G-quadruplex case study

For the KRAS G-quadruplex case study (Fig. 5), we generated 10,077 unique molecules across four independent sampling streams conditioned on the BER102 site of the KRAS promoter G-quadruplex (PDB 7X8M) using the fine-tuned Nucleic2smol checkpoint. Post-processing then proceeded in two stages.

##### Library expansion

Cutting each generated molecule into ring fragments and removing duplicates gave 9,278 unique fragments. We kept fragments with a smina score ≤ −2.5 kcal mol*^−^*^1^, QED *>* 0.5, SA score *<* 2.0, at least three interacting atoms and at most 14 heavy atoms, leaving a pool of 717 fragments. At degree-two aromatic heteroatom positions in five- or six-membered rings, we enumerated N, O, S and C substitutions (subject to valence checks) to obtain 1,588 variants, each scored with rDock [22] in the BER102 pocket. Variants were then recombined at matching attachment sites, where each site records the fragment atom along with the element and original coordinates of the neighbouring atom removed during cutting. Pairs whose removed atoms were of the same element and ≤ 1.0 Å apart were linked by placing a bridging atom of that element at their midpoint. Out of 216,092 candidate pairs, 9,812 passed geometry checks and deduplicated to 1,721 unique products.

##### Scoring and selection

Filtering the assembled products for drug-likeness and synthesizability (QED ≥ 0.5 and SA score ≤ 2.16, the pool median) retained 785 molecules. We relaxed each in the BER102 pocket using multi-seed minimise-in-place docking (three seeds, five runs per seed, keeping the lowest-intermolecular-energy pose within 2.0 Å RMSD), which resolved 728 molecules. Of the six submodels in the RNAsmol interaction-scoring ensemble [23], one produced constant binder-probability scores across the candidates (standard deviation ≤ 10*^−^*^6^) and was dropped, leaving five active rankers. Each active ranker voted for candidates in the top half of its ranking; we assigned a molecule to Tier-1 if it received at least ⌊*k/*2⌋+ 1 of the *k* = 5 votes (≥ 3 of 5) and also ranked in the top half by relaxed rDock score. This yielded 293 Tier-1 candidates, which we queried against PubChem for registration and commercial availability.

##### Experimental assessment

The top-ranked vendor-listed Tier-1 compound, 2,2*^′^*-methylenebis(benzothiazole) (PubChem CID 74755), was purchased and evaluated in the ThT fluorescence competition assay described below.

### 3.3 Data preparation

For ligand-only pretraining, we assembled ∼2.4 million molecules from ZINC [24] and ChEMBL [25], generated 3D conformers with ETKDG [26] in RDKit [27] and energy-minimised them with MMFF94 [28], keeping the lowest-energy conformer per molecule. Following ED2Mol [16], we computed simulated electron-density maps for each conformer via Fourier transformation of atomic structure factors in cctbx [29] at 3.5 Å resolution on a 50 × 50 × 50 Å cubic grid (space group *P* 1). High-density grid points (*ρ*(**r**) *> ρ*_0_) were sampled and tagged with hydrogen-bond donor/acceptor pharmacophore labels to form the pretraining point clouds.

For pocket-conditioned fine-tuning, we combined experimentally solved protein–ligand structures from the PDB [13] and docked poses from CrossDocked2020 [14] with our curated nucleic-acid–ligand set, yielding 126,899 protein–ligand training complexes and 718 nucleic-acid–ligand records (Extended Data Table 7). To avoid structural leakage against DUD-E, we filtered the protein training set in two stages: pockets were first screened with a 12-dimensional shape descriptor (mean, standard deviation, skewness and kurtosis of centroid distances, pairwise distances and sampled triangle areas), and surviving candidates were aligned to every DUD-E test pocket by Iterative Closest Point (ICP) with Kabsch alignment, excluding any training pocket with ICP RMSD *<* 2.0 Å.

The nucleic-acid set was deduplicated by sequence and structure similarity into 718 records (437 RNA, 274 DNA and 7 hybrid entries by RCSB polymer annotation; Supplementary Table 6) and split into 353 training and 365 validation records. Pockets were clustered by pairwise TM-score so that every member of a cluster had TM-score ≥ 0.45 to all other members in that cluster. Clusters containing any of the 27 RNA evaluation targets were removed first, and the remaining clusters were assigned whole to either training or validation; consequently, no PDB structure identifier is shared across splits and none of the 27 evaluation targets appears in either partition (Supplementary Table 7). During preprocessing, nucleic-acid residue names are mapped to generic nucleotide labels. For both proteins and nucleic acids, we extract atomic coordinates and shared physicochemical features: pharmacophore labels from the RDKit feature factory [27], hybridisation states from the molecular graph, van der Waals radii from the element table and Gasteiger partial charges from RDKit. All ligands are standardised in RDKit [27] for consistent atom typing and bond orders.

### 3.4 Training details

We implemented Nucleic2smol in PyTorch [30] and PyTorch Geometric (PyG) [31], using RDKit [27] and PyMOL [32] for structure processing and visualisation. The model uses 128 hidden channels, nine attention layers and 16 attention heads (full configuration in Extended Data Table 6; forward-pass specification in Supplementary Note 3).

During ligand-only electron-density pretraining, we pair the Bayesian-flow loss with a self-supervised contrastive term. Two views of each ligand are created by perturbing the flow time (*t*_aug_ = *t* + 0.1 *ɛ*, *ɛ* ∼ N(0, 1), clipped to the valid range), and a symmetric InfoNCE loss pulls neighbouring flow states of the same molecule together while pushing different molecules apart (Fig. 1). For pocket-conditioned fine-tuning, we use the Muon optimiser [21] (learning rate 10*^−^*^5^, weight decay 0.01, 4,900-step linear warmup, validation-loss plateau scheduler with factor 0.8, patience 50 and minimum learning rate 10*^−^*^6^), gradient clipping at 8.0, batch size 20, alignment weights of 0.1 and random seed 1234. The frozen teacher is initialised from pretraining step 369,999, and the full fine-tuned model is evaluated at step 111,429.

#### 3.4.1 Molecule reconstruction

We convert generated atom clouds to molecular graphs by inferring bonds from inter-atomic distances, perceiving bond orders and sanitising in RDKit. Specifically, the atom cloud is first loaded into OpenBabel with every atom temporarily assigned as carbon so that initial connectivity uses uniform covalent radii and connects any atom pair closer than 1.3 times the sum of their covalent radii. Per-atom maximum valences are capped at the smaller of the OpenBabel and RDKit defaults (allowing a sulfone exception for sulfur bonded to two or more oxygens), and bonds between two monovalent atoms are removed. OpenBabel then adds polar hydrogens and perceives bond orders, after which original element types are restored, heteroatom formal charges are adjusted to match perceived valences and the molecule is neutralised or discarded if valence or RDKit sanitisation fails. Passing molecules are canonicalised and run through the same docking and property pipeline for every method.

We define a target as evaluable for a given method if at least one generated molecule survives sanitisation and docks with a negative score. Molecule-level summaries (the property, geometry and retention-curve distributions in the radar and rank-grid panels, as well as yield denominators) pool all valid generations across all 37 RNA systems. Thus, the 239 retained molecules at the final tier are counted over the 27 shared evaluable targets, while the 0.68% yield uses the 35,358 valid molecules pooled across all 37 systems. On DUD-E, Fig. 2b and the ECFP4 axis use the fixed 101-target reference universe (scoring targets without valid output as unrecovered), whereas Fig. 2c reports absolute screening-retention counts across each method’s own outputs without requiring reference actives. The DUD-E sensitivity analysis likewise uses all 101 reference targets (zero recovery where a method fails); the fine-tuning-analogue filter retains all 101 targets, whereas the pretraining-analogue filter yields 98 after three targets lose all reference actives.

### 3.5 Evaluation

We evaluate Nucleic2smol and the baselines along four axes: drug-likeness, conformational validity, docking and minimisation compatibility, and bioactive molecule recovery.

#### 3.5.1 External generators

We compare against six public structure-based generators using their released protein-trained checkpoints and default or documented sampling settings and then apply the same docking, filtering and evaluation pipeline. **MolCRAFT** uses a BFN conditioned on pocket atoms and amino-acid residue types. **Pocket2Mol** generates atoms and bonds autoregressively using residue-type pocket features. **ED2Mol** runs fragment-level diffusion conditioned on a ligand electron-density map and takes no residue-type input. **DiffSBDD** is an SE(3)-equivariant diffusion model operating on a C*α*-level pocket representation. **GraphBP** is an autoregressive normalising flow that places atoms sequentially in local frames defined by three nearby pocket atoms, using elemental types without residue labels. **FLAG** assembles molecules autoregressively from a learned motif vocabulary conditioned on the pocket.

Four of these models (MolCRAFT, Pocket2Mol, DiffSBDD and FLAG) expect an amino-acid residue-type channel with no nucleotide counterpart. On the RNA test set, we therefore assign each nucleotide one of the 20 amino-acid types pseudorandomly before inference (fixed across the benchmark, with atomic coordinates unchanged); for DiffSBDD, which expects one C*α* per residue, we substitute the C1*^′^* atom where no C*α* exists. The sensitivity of each residue-channel baseline to this randomisation is measured on DUD-E in Extended Data Table 8. For ED2Mol, we follow its published test-time protocol: a pocket electron-density map computed with cctbx predicts a ligand density map, which then conditions generation without using any reference-ligand density.

#### 3.5.2 Drug-like properties

We compute QED [33] and SA score [34] for each valid molecule using RDKit [27].

#### 3.5.3 Conformational validity

We measure conformational **strain energy** with PoseCheck [35], defined as the energy difference between the docked geometry and its nearest force-field local minimum; lower values indicate more relaxed conformations. To keep every molecule-level metric on the same footing, strain is evaluated on the smina-minimised pose. Molecules whose strain calculation times out at 30 s or exceeds 10^4^ kcal mol*^−^*^1^ are marked as failed and kept in the denominator. We report both the censored median strain (Table 1) and the fraction of molecules at or below 200 kcal mol*^−^*^1^ (Extended Data Table 9), and compute the strain axis as the retention-curve integral over log_10_ strain from 10 to 10^4^ kcal mol*^−^*^1^. As an experimental calibration check, the 37 crystallographic ligands from the RNA test set gave a median strain of 49 kcal mol*^−^*^1^ and a 95th percentile of 746 kcal mol*^−^*^1^ under the exact same protocol, with 81% at or below 200 kcal mol*^−^*^1^ (Extended Data Table 5).

#### 3.5.4 Docking and minimisation compatibility

Rigid-receptor docking is run with smina [36] (an AutoDock Vina fork [37]) using default settings. Minimise-in-place locally optimises each generated pose inside the fixed receptor, giving both a docking score (kcal mol*^−^*^1^) and a pose-relaxation RMSD measuring how far the pose moves during minimisation. From the docking score, topological polar surface area (TPSA) and predicted octanol–water partition coefficient (logP), we compute two efficiency metrics:

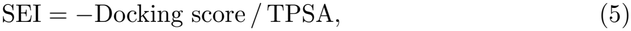

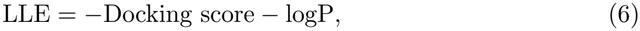

with SEI in kcal mol*^−^*^1^ per Å^2^. Both sign conventions assume negative docking scores.

#### 3.5.5 Bioactive molecule recovery

We assess bioactive recovery via Morgan/ECFP4 fingerprint similarity (radius two, diameter four, 2,048 bits) [38] to each target’s known active ligands.

##### ECFP4 Tanimoto similarity

For target *i* with reference active set *A_i_*, each generated molecule *j* is scored by its best Tanimoto match to the reference actives, *s_ij_* = max*_a∈Ai_* Tanimoto(ECFP4*_j_,* ECFP4*_a_*). While we also report per-target medians of *s_ij_*, our primary recovery statistic (ECFP4-TS) is defined at the target level below.

##### Target recovery

Over a fixed similarity window [*l, u*] = [0.25, 0.50], a target’s recovery curve is

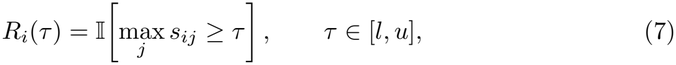

and its recovery score is the mean across that window,

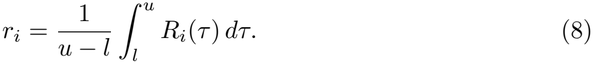

A method’s overall recovery is 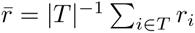 across a fixed target universe *T* (101 DUD-E targets with reference actives, or the 27 shared evaluable RNA targets), with *r_i_* = 0 whenever a method produces no valid molecule on target *i*. Curves in Fig. 2b,e are plotted over *τ* = 0.20–0.50, while all numerical recovery values in the text, tables and figures integrate [0.25, 0.50].

#### 3.5.6 Statistical summaries

Unless noted otherwise, we summarise molecule-level metrics by taking the median within each target before aggregating across targets, and perform paired comparisons over the targets shared by the two methods using two-sided Wilcoxon signed-rank tests. Yield percentages divide the retained molecule count by the total number of valid generated molecules (passing RDKit sanitisation with a negative docking score) pooled across all 37 RNA systems (or all evaluated DUD-E targets). The four-tier screening cascade applies progressively stricter cuts: Pharma. (docking score *<* −8 kcal mol*^−^*^1^, QED *>* 0.5, SA *<* 5), +SEI (adding SEI *>* 0.1), Strict (docking score *<* −9 kcal mol*^−^*^1^, QED *>* 0.5, SA *<* 5, SEI *>* 0.15) and the final tier (further requiring QED *>* 0.6, SA *<* 4, SEI *>* 0.2 and strain *<* 200 kcal mol*^−^*^1^).

#### 3.5.7 Metric normalisation

Figs. 2a,d and 3a show the same seven direction-corrected scores *s_m_* ∈ [0, 1] (higher is always better) in two formats: a radar chart in Fig. 3a with radial coordinate *r_m_* = 1 + 2*s_m_* (mapping *s_m_* = 0 to *r* = 1 and *s_m_* = 1 to *r* = 3), and method-by-metric rank grids in Figs. 2a,d (avoiding seven overlapping polygons) where bubble size and shading encode method rank on each axis. The six property axes pool molecules across targets, whereas the ECFP4 axis weights targets equally; paired statistical tests operate on per-target medians, and the screening funnel reports raw molecule counts and target coverage.

##### Docking score, RMSD, QED, SA score, SEI and strain energy

For each metric, *s_m_* is the mean molecule-retention fraction over a fixed threshold interval 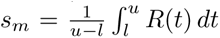, where *R*(*t*) = *P* (value ≤ *t*) for lower-is-better metrics (docking score, RMSD, SA score, strain) and *R*(*t*) = *P* (value ≥ *t*) for higher-is-better metrics (QED, SEI). The intervals are [−11, −3] kcal mol*^−^*^1^ for docking score, [0, 3] Å for RMSD, [0, 1] for QED, [1, 7] for SA score, [0, 0.3] for SEI and [1, 4] on a log_10_ scale (10 to 10^4^ kcal mol*^−^*^1^) for strain. Molecules exceeding 10^4^ kcal mol*^−^*^1^ or failing strain evaluation contribute *R*(*t*) = 0 everywhere and stay in the denominator. Raw medians are listed in Table 1 and normalised scores in Extended Data Table 9; because these six axes use fixed physical ranges, they are directly comparable across figures.

##### ECFP4 recovery

Because the recovery score in Eqs. (7)–(8) already lies in [0, 1], we use it directly as *s_m_* without rescaling across methods. Normalising against a permutation null makes the score sensitive to molecule counts and target mix and collapses several methods to zero on this benchmark. We therefore restrict the permutation null (1,000 shuffles of molecule-to-target labels, recomputing similarity against the newly assigned target’s actives) to the target-class discrimination analysis in Supplementary Note 8. Both observed and null recoveries use the fixed 101-target (DUD-E) and 27-target (RNA) universes.

### 3.6 Chemical-overlap audit

We standardised all RNA and DUD-E reference actives in RDKit 2024.09.6 as canonical isomeric SMILES, and also extracted neutralised largest-fragment parents and nonchiral Bemis–Murcko scaffolds. For every active, we checked exact identity, parent identity, scaffold overlap and maximum ECFP4 Tanimoto similarity (radius two, 2,048 bits, nonchiral) against both the fine-tuning partitions (train, validation, unused and DUD-E-excluded records) and the ligand-only pretraining library (2,287,199 unique canonical SMILES); the two sources are reported separately because pretraining contains no pocket labels. For generated molecules, exact overlap and fine-tuning similarity were computed over all 613,286 unique molecules across both benchmarks, whereas similarity to the 2.29-million-molecule pretraining library was estimated from a stratified sample of ∼4,000 unique generated molecules per benchmark and method (sample sizes and Wilson intervals in Supplementary Table 1). We also matched Bemis–Murcko scaffolds of screening-cascade survivors against the fine-tuning and pretraining scaffold sets (Supplementary Table 8).

### 3.7 Recovery sensitivity analysis

The sensitivity analyses in Fig. 3g and Extended Data Tables 2 and 3 keep the recovery definition of Eqs. (7)–(8), similarity window and missing-output handling unchanged, varying only which reference actives are retained. In separate runs, we excluded reference actives that matched the fine-tuning training set exactly or had a maximum ECFP4 similarity above the threshold to either the fine-tuning training set or the pretraining library. For each cut, filtered and unfiltered recovery were recomputed on the *same* subset of eligible targets (those retaining at least one active and present across all compared configurations), so that changes reflect reference chemistry and not target composition.

### 3.8 G-quadruplex assays (ThT displacement and RT-qPCR)

To test whether candidate molecules displace thioflavin T (ThT) from the KRAS promoter G-quadruplex (G4), we used a fluorescence competition assay. ThT becomes strongly fluorescent in the presence of G4 DNA, so displacement of ThT lowers the fluorescence. Fluorescence was measured on a Fluoromax-4 spectrofluorometer (HORIBA), using a quartz cuvette with a 10 × 10 mm path length, with 5 nm excitation and emission slit widths unless otherwise specified. Unless otherwise noted, chemical reagents and solvents were purchased from Sigma-Aldrich GmbH and used without further purification.

The tested compound, 2,2*^′^*-methylenebis(benzothiazole) (PubChem CID 74755), was purchased from Merck Company (cat. no. BDPH9BCD844A) after structural verification and used without further purification.

Oligonucleotides were HPLC-purified and purchased from Sangon Biotech (Shanghai, China). The KRAS promoter G-quadruplex and the RT-qPCR primers are listed in Supplementary Table 5. Stock solutions were prepared by dissolving the oligonucleotides directly in 10 mM Tris–HCl buffer (100 mM KCl, pH 7.4) and annealed in a 90 *^◦^*C water bath for 5 min followed by slow cooling to 4 *^◦^*C. Three independent measurements were taken at each concentration, and buffer-only and buffer-plus-dye controls were included in every run.

A549 cells were plated in 6-well plates (2 × 10^5^ cells per well) and allowed to adhere for 24 h, then treated with candidate 01 at the indicated concentrations for 8 h. Total RNA was isolated with an RNA extraction kit (TransGen Biotech, China) following the manufacturer’s instructions, quantified by UV–Vis spectrophotometry (NanoDrop One, Thermo) and reverse-transcribed into complementary DNA with the HiScript Q RT SuperMix kit (Vazyme Biotech, China). RT-qPCR used a LightCycler 480 II system (Roche, Germany) with SYBR Green detection, and target gene expression was normalised to GAPDH as the endogenous reference. All reactions were run in triplicate in two independent experiments, each with three biological replicates.

### 3.9 Scope of the analyses

The RNA test set contains 37 RNA systems, of which 27 passed validity filtering (exclusions in the per-target tables). All docking-derived scores (docking score, SEI and LLE) use rigid-receptor smina scoring. The reported RMSD measures pose relaxation during local minimisation. Ligand-scoring methods such as RNAmigos2 [7] do not generate molecules. The chemical-overlap audit quantifies overlap between evaluation actives, the training and pretraining ligand sets, and generated molecules, and measures recovery after removing overlapping references, with pretraining-library similarity for generated molecules estimated from a stratified sample. ECFP4-TS measures chemical similarity to known actives. The experimental validation comprises dye-competition and live-cell imaging assays on the Clivia RNA aptamer and ThT displacement and RT-qPCR assays on the KRAS promoter DNA G-quadruplex.

## Data availability

The study uses public resources including ZINC, ChEMBL, CrossDocked2020, the PDB, the RNA test set, DUD-E, and PubChem, as described in Methods. The code repository at https://github.com/Gallo13th/Nucleic2smol provides processed benchmark inputs, generated-molecule tables with per-target statistics and random seeds, and virtual-screening summaries. It also provides figure source data, raw Clivia and thioflavin T fluorescence measurements, qPCR data and per-cell cellular-imaging measurements. Large training datasets including the 2,368,986-entry electron-density pretraining corpus, ExpDB, RNALigand and CrossDocked LMDBs, model checkpoints and generated-output archives are archived at https://doi.org/10.5281/zenodo.25277000. Split archives are accompanied by reassembly instructions and SHA-256 checksums.

## Code availability

Source code for model training, generation, evaluation, virtual-screening analysis and figure reproduction is available in https://github.com/Gallo13th/Nucleic2smol (main branch; MIT License). Large training databases, model checkpoints and generated-output archives are archived at https://doi.org/10.5281/zenodo.25277000.

## Acknowledgements

We thank the BioComputing Platform of the Tsinghua University Branch of China National Center for Protein Sciences for computational support.

## Author contributions

L.G. designed the model and computational experiments, implemented the method and wrote the manuscript. Y.L. designed and performed the wet-lab experiments. W.Z. and J.C. contributed to model design and writing. W.W. and Y.M. performed the fluorescence assays and RT-qPCR. B.S., X.L. and Z.J.L. initiated the knowledge-transfer strategy and supervised the project. All authors contributed to the writing of the manuscript.

