## Supplementary Information for "Bridging protein and nucleic-acid pockets for structure-based small-molecule design"


The Supplementary Information covers the fixed-atom generation mode, implementation and reproducibility details, the provenance of the KRAS ligand, the forward-pass specification, the chemical-overlap audit and the target-specificity control, with eight tables and the sampling algorithm. Extended Data figures and tables are provided separately.

##### Contents



| Item | Content |
| --- | --- |
| Supplementary Note 1 | Chemical-overlap audit and recovery sensitivity |
| Supplementary Note 2 | Provenance of the fragment-based KRAS G-quadruplex ligand |
| Supplementary Note 3 | Forward-pass specification of the evaluated configuration |
| Supplementary Note 4 | Reproducibility and implementation details |
| Supplementary Note 5 | Cavity-volume model for the ligand heavy-atom count |
| Supplementary Note 6 | Generation with fixed atom subsets |
| Supplementary Note 7 | Synthesis and characterisation of the Clivia scaffold |
| Supplementary Note 8 | Target-class discrimination of ECFP4 recovery |
| Supplementary Table 1 | Chemical overlap of benchmark reference and generated molecules with the training data |
| Supplementary Table 2 | Structure-identifier exclusion sensitivity |
| Supplementary Table 3 | Scaffold counts at matched library sizes |
| Supplementary Table 4 | Notation |
| Supplementary Table 5 | DNA sequences used in this study |
| Supplementary Table 6 | PDB entry modality and base-composition check |
| Supplementary Table 7 | Structure identifiers of the training, validation and evaluation partitions |
| Supplementary Table 8 | Training-scaffold overlap of screened molecules |
| Supplementary Algorithm 1 | Nucleic2smol sampling procedure |

### Supplementary Note 1 | Chemical-overlap audit and recovery sensitivity

Chemical overlap was quantified between benchmark reference actives, the fine-tuning training partition and the ligand-only pretraining library to establish how much of the retrospective ECFP4-Tanimoto recovery reflects chemical familiarity and how much depends on pocket-conditioned generation. Per-molecule counts and percentages are in Supplementary Table 1, and recovery values under each exclusion are in Extended Data Tables 2 and 3.

Identity between Nucleic2smol outputs and fine-tuning training ligands is rare, so the fine-tuning split does not explain the recovery signal. Higher similarity to the pretraining library is expected because pretraining exposes the model to a broad chemical space; targets whose reference actives fall in that space are those the model is designed to handle. Excluding targets with actives resembling the fine-tuning partition leaves Nucleic2smol ahead on both benchmarks, confirming the fine-tuning split does not drive the ranking. Excluding targets with actives resembling the pretraining library changes the order: Nucleic2smol falls to 0.053 on RNA (ED2Mol: 0.085) and to 0.238 on DUD-E (DiffSBDD: 0.455). DiffSBDD's DUD-E recovery remains nearly unaffected (0.447 to 0.455). These shifts follow from removing targets that the pretraining stage was designed to cover.

Excluding reference actives by structure identifier gives the same results as excluding them by record: the eligible-target set shrinks, but the ranking between methods is unchanged.

### Supplementary Note 2 | Provenance of the fragment-based KRAS G-quadruplex ligand

The 2,2$'$-methylenebis(benzothiazole) molecule was produced by the fragment-recombination workflow (Fig. 5); the crystallographic berberine ligand was not used as a template. Its benzothiazole ring systems derive from the pooled ring fragments and their heteroatom variants, joined through a matched attachment site (same removed-neighbour element; neighbour-position separation $\leq 1.0$ Å, Methods). The molecule's BER102 pose is the relaxed multi-seed docking pose from this workflow. Because the fragment pool was generated from the BER102 pocket, the assembled pose occupies the same site as the crystallographic ligand.

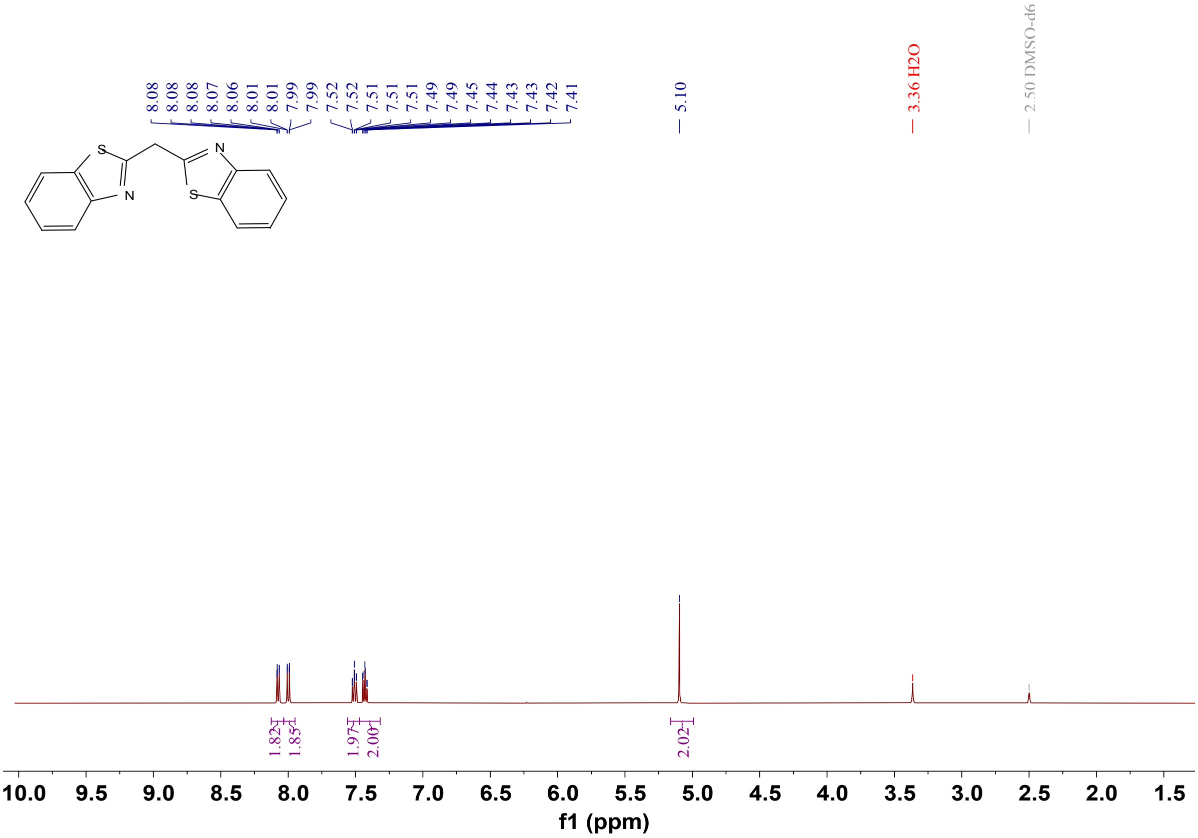


**$^{1}$H NMR spectrum of candidate 01 (500 MHz, DMSO-$d_6$).**

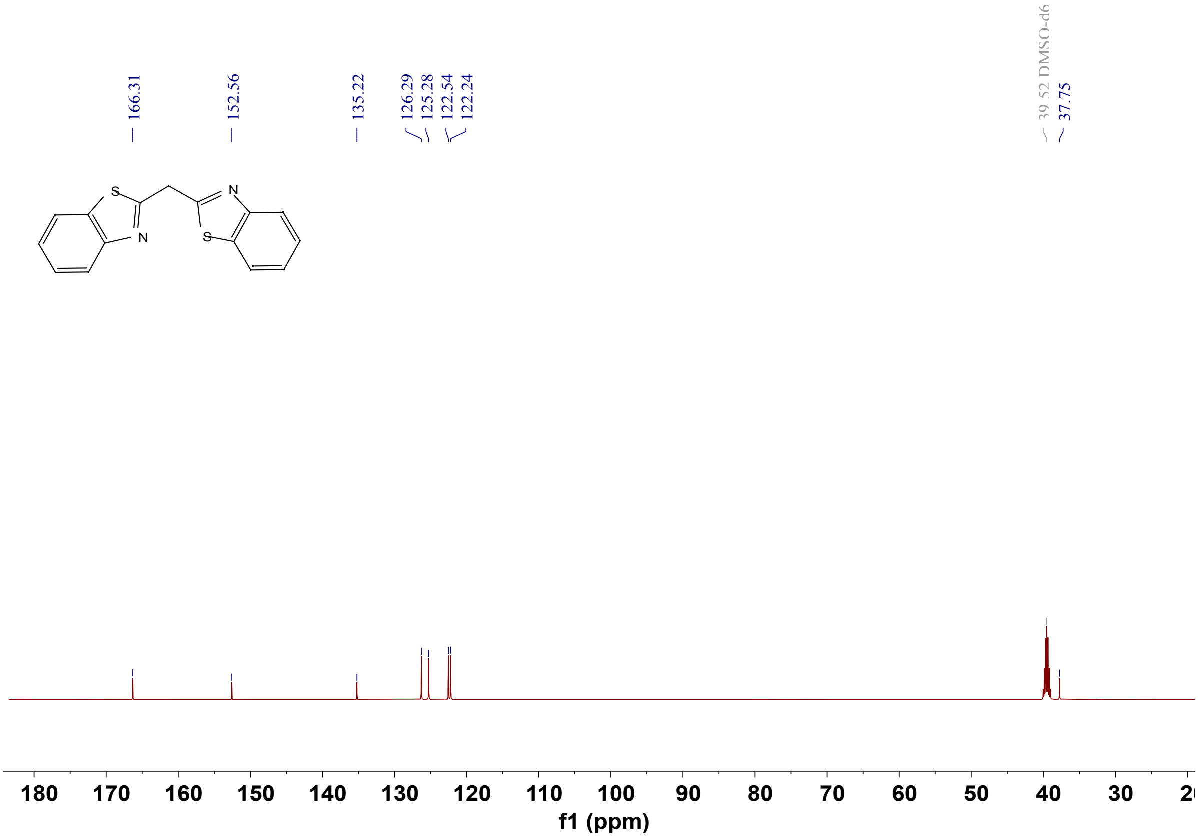


**$^{13}C$ NMR spectrum of candidate 01 (126 MHz, DMSO-$d_6$).**

### Supplementary Note 3 | Forward-pass specification of the evaluated configuration

The teacher and the student have separate parameters; in the fine-tuning configuration both are initialised from checkpoint step 369999. Teacher calls use electron-density conditioning with empty pocket inputs, and student calls use pocket conditioning with empty electron-density inputs. Both receive the same noisy ligand state.

**Algorithm 1** Constrained training step as implemented

**Require:** Ligand coordinates $X$, types $V$, pocket $P$, simulated ligand density $E$, timestep $t$

1: Generate one noisy ligand state $(\mu_t, \theta_t)$ using the Bayesian-flow updates

2: With gradients disabled, compute $(X_T, p_T, h_T) \leftarrow f_T(\mu_t, \theta_t, t, E, \varnothing)$

3: Compute $(X_S, p_S, h_S) \leftarrow f_S(\mu_t, \theta_t, t, \varnothing, P)$

4: **Output alignment.** $L_x \leftarrow \mathrm{mean}_i \, \|X_{T,i} - X_{S,i}\|^2$ and $L_p \leftarrow \frac{1}{2} \, \mathrm{mean}_i [\mathrm{KL}(p_{T,i} \| p_{S,i}) + \mathrm{KL}(p_{S,i} \| p_{T,i})]$

5: $w \leftarrow \mathrm{sigmoid}(10(t - 0.5))$, which increases with $t$ so the alignment acts most strongly as $t \to 1$

6: **Contrastive term.** Pool $h_S$ and $h_T$ into molecule-level representations $z_S, z_T$ by attention pooling, project both through a shared projection head and $L_2$-normalise

7: $L_{\mathrm{contrastive}} \leftarrow$ symmetric InfoNCE between $\{z_S\}$ and $\{z_T\}$, with the student and teacher views of the same molecule as the positive pair

8: $L \leftarrow \mathrm{mean}_i [w_i (L_{\mathrm{coord},i} + L_{\mathrm{type},i})] + 0.1 \, w \, (L_x + L_p) + 0.1 \, L_{\mathrm{contrastive}}$

9: Update student parameters only; the teacher is frozen

The teacher–student constraint therefore acts on the two paths’ *outputs*: the predicted coordinates and the predicted atom-type distributions. The contrastive term instead acts on pooled molecule-level representations of the two paths, and corresponds to the $d(z_{\mathrm{ED}}, z_{\mathrm{lig}})$ distance drawn in the latent-space panel of Fig. 1. It is the objective that distinguishes the full-model configuration from Pretrain+Constrain, which applies the alignment term only.

### Supplementary Note 4 | Reproducibility and implementation details

Code and selected metadata are available as described in Data availability. Provenance records, reference tables and structure-identifier cross-checks are included. Large training databases, model checkpoints and benchmark outputs require separate deposition.

### Supplementary Note 5 | Cavity-volume model for the ligand heavy-atom count

The number of ligand heavy atoms is drawn before generation from a piecewise-Gaussian model keyed by the cavity volume of the conditioning pocket. Two tables were compiled, one for protein pockets and one for nucleic-acid pockets, from the ligand–pocket pairs of the training complexes (223,130 protein-complex and 1,682 nucleic-acid-complex pockets). The cavity volume of a pocket is the convex-hull volume of its atom coordinates. Volumes were binned into 50 intervals spanning 1–1,558 $Å^3$; for every interval the table stores the mean $\mu$ and standard deviation $\sigma$ of the ligand heavy-atom count observed in that interval.

At generation, the cavity volume of the conditioning pocket selects one interval and the heavy-atom count is drawn from $\mathcal{N}(\mu, \sigma^2)$, clamped to $\mu \pm 1.5\sigma$ and to at least one atom. The same tables are used for all benchmark and case-study generations. The tables and the loader that applies them are distributed with the code (Code availability).

### Supplementary Note 6 | Generation with fixed atom subsets

Nucleic2smol includes an optional fixed-subset generation mode that retains specified atom positions and types (Algorithm 2). All reported benchmarks and both experimental case studies (the Clivia aptamer and the KRAS G-quadruplex) use unconstrained generation from the target pocket without fixed ligand fragments (Methods).

For scaffold-based redesign, this mode conditions generation on a subset of atoms with fixed positions and types (the fixed subset). The fixed atoms are made to follow the same forward Bayesian-flow dynamics used during training, whereas the remaining (free) atoms are generated through the standard reverse sampling process. Algorithm 2 gives the corresponding fixed-code procedure.

**Algorithm 2** Seed-constrained inpainting sampling

**Require:** Fixed atom mask $\mathbf{m} \in \{0,1\}^N$, fixed positions $\mathbf{X}_{\text{fixed}}$, fixed types $\mathbf{T}_{\text{fixed}}$ (one-hot), sampling steps $T$, pocket conditioning $\mathcal{P}$

**Ensure:** Generated ligand whose seed atoms equal $(\mathbf{X}_{\text{fixed}}, \mathbf{T}_{\text{fixed}})$

**Phase 1: Pre-compute forward states for fixed atoms**

**for** $i \leftarrow 0$ to $T$ **do**

$t_i \leftarrow i/T$

$\gamma_i \leftarrow 1 - \sigma_1^{2t_i}$

$\boldsymbol{\mu}_{\text{coord}}^{\text{fixed}}[i, \mathbf{m}] \leftarrow \gamma_i \cdot \mathbf{X}_{\text{fixed}}$

$\boldsymbol{\theta}_{\text{type}}^{\text{fixed}}[i, \mathbf{m}] \leftarrow \mathbf{T}_{\text{fixed}}$

**end for**

**Phase 2: Initialise free atoms**

$\boldsymbol{\mu}_{\text{coord}}^{(0)}[\neg\mathbf{m}] \leftarrow \mathbf{0}$

$\boldsymbol{\theta}_{\text{type}}^{(0)}[\neg\mathbf{m}] \leftarrow \mathbf{1}/K$

**Phase 3: Joint reverse sampling with fixed-atom states**

**for** $i \leftarrow 1$ to $T$ **do**

$t \leftarrow (i-1)/T, \quad t^+ \leftarrow i/T$

**Assemble input coordinate and atom-type distributions** (fixed atoms from the precomputed forward states, free atoms from the running state):

$\boldsymbol{\mu}_{\text{coord}}^{\text{input}} \leftarrow \boldsymbol{\mu}_{\text{coord}}^{\text{fixed}}[i-1, \mathbf{m}]$ on $\mathbf{m}$; $\boldsymbol{\mu}_{\text{coord}}^{(i-1)}[\neg\mathbf{m}]$ elsewhere

$\boldsymbol{\theta}_{\text{type}}^{\text{input}} \leftarrow \boldsymbol{\theta}_{\text{type}}^{\text{fixed}}[i-1, \mathbf{m}]$ on $\mathbf{m}$; $\boldsymbol{\theta}_{\text{type}}^{(i-1)}[\neg\mathbf{m}]$ elsewhere

**Model prediction on the full graph** (fixed atoms included):

$\hat{\mathbf{X}}^{(i)}, \hat{\mathbf{p}}_0^{(i)} \leftarrow \text{Nucleic2smol}(\boldsymbol{\mu}_{\text{coord}}^{\text{input}}, \boldsymbol{\theta}_{\text{type}}^{\text{input}}, t, \mathcal{P})$

**Sample atom types** for output bookkeeping:

$k \sim \text{Categorical}(\hat{\mathbf{p}}_0^{(i)}); \quad k[\mathbf{m}] \leftarrow$ fixed classes of $\mathbf{T}_{\text{fixed}}$

**Closed-form Bayesian-flow update of free atoms at $t^+$:**

$\gamma^+ \leftarrow 1 - \sigma_1^{2t^+}$

$\boldsymbol{\mu}_{\text{coord}}^{(i)}[\neg\mathbf{m}] \leftarrow \gamma^+ \hat{\mathbf{X}}^{(i)}[\neg\mathbf{m}] + \sqrt{\gamma^+(1-\gamma^+)}\, \boldsymbol{\epsilon}_{\text{coord}}, \quad \boldsymbol{\epsilon}_{\text{coord}} \sim \mathcal{N}(\mathbf{0}, \mathbf{I})$

$\boldsymbol{\theta}_{\text{type}}^{(i)}[\neg\mathbf{m}] \leftarrow \text{softmax}\big(\beta_1(t^+)^2(K\hat{\mathbf{p}}_0^{(i)}[\neg\mathbf{m}] - \mathbf{1}) + \sqrt{\beta_1(t^+)^2 K}\, \boldsymbol{\epsilon}_{\text{type}}\big), \quad \boldsymbol{\epsilon}_{\text{type}} \sim \mathcal{N}(\mathbf{0}, \mathbf{I})$

**Fixed-subset update:** fixed atoms are excluded from both updates (their states enter only via the assembled inputs).

**end for**

**Final prediction at** $t = 1$ with inputs assembled from $\boldsymbol{\mu}^{\text{fixed}}[T, \mathbf{m}]$, $\boldsymbol{\theta}^{\text{fixed}}[T, \mathbf{m}]$ and the final free-atom states:

$\hat{\mathbf{X}}_{\text{final}}, \hat{\mathbf{p}}_{0,\text{final}} \leftarrow \text{Nucleic2smol}(\boldsymbol{\mu}_{\text{coord}}^{\text{input}}, \boldsymbol{\theta}_{\text{type}}^{\text{input}}, 1, \mathcal{P})$

**return** $\hat{\mathbf{X}}_{\text{final}}$, $\hat{\mathbf{p}}_{0,\text{final}}$ (seed atoms read out as $\mathbf{X}_{\text{fixed}}$, $\mathbf{T}_{\text{fixed}}$)

Fixed atoms follow precomputed forward trajectories: coordinates follow $\boldsymbol{\mu}(t) = \gamma(t) \cdot \mathbf{X}_{\text{fixed}}$ with $\gamma(t) = 1 - \sigma_1^{2t}$, and atom-type distributions are held at the one-hot fixed-subset types. These states are inserted into the sampler at every step and overwrite any update to the fixed atoms; the sampled class of a fixed atom is likewise overwritten with its seed class. Free atoms are initialised from the prior ($\boldsymbol{\mu} = \mathbf{0}$, $\boldsymbol{\theta} = \mathbf{1}/K$) and are refreshed at each step by the closed-form Bayesian-flow updates applied to the model's own prediction $(\hat{\mathbf{X}}, \hat{\mathbf{p}}_0)$ at $t^+$. A variant that instead accumulates message-passing updates with precision $\rho_{\text{coord}}$ (the update style sketched in the main-text sampling algorithm) is also implemented; both variants share Phases 1, 2 and the fixed-atom-state structure above. The model processes the complete graph of fixed and free atoms at every step, allowing the fixed subset to condition the placement and atom types of the generated remainder.

### Supplementary Note 7 | Synthesis and characterisation of the Clivia scaffold

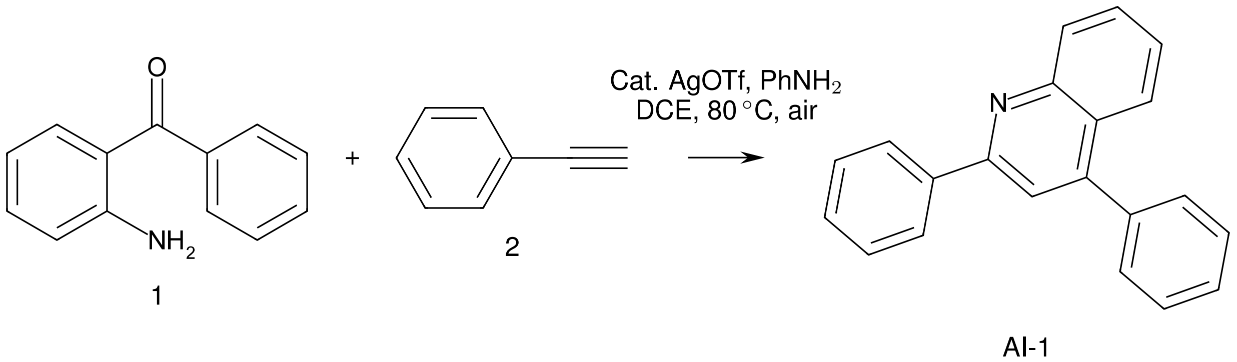


**Synthesis of AI-1.** Reagents and conditions: AgOTf (5 mol%), aniline, 1,2-dichloroethane, 80 °C, air.

The scaffold tested in the Clivia case study, 2,4-diphenylquinoline (AI-1), was prepared by a one-pot three-component reaction. A solution of 2-aminobenzophenone (197 mg, 1 mmol) in 1,2-dichloroethane (5 ml) was treated with phenylacetylene (0.166 ml, 1.5 mmol), aniline (0.182 ml, 2.0 mmol) and AgOTf (6.4 mg, 5 mol%, 0.05 M in THF), and the resulting mixture was stirred at 80 °C for 3 h in air. After cooling to room temperature the solvent was removed under vacuum and the residue was purified by silica-gel chromatography (petroleum ether/ethyl acetate, 10:1) to give AI-1 as a yellow solid (86.4%).

$^{1}H$ NMR spectra were recorded on a 500-MHz Bruker DMX-500 spectrometer and referenced to dimethyl sulfoxide-$d_6$ ($\delta$ 2.54 for $^{1}H$, $\delta$ 39.52 for $^{13}C$); all reagents were used as received and all solvents were of ACS grade.

$^{1}H$ NMR (500 MHz, DMSO-$d_6$): $\delta$ 8.36–8.30 (m, 2H), 8.17 (dd, $J = 8.5$, 1.2 Hz, 1H), 8.02 (s, 1H), 7.86 (dd, $J = 8.5$, 1.4 Hz, 1H), 7.80 (ddd, $J = 8.4$, 6.8, 1.4 Hz, 1H), 7.68–7.45 (m, 9H).

$^{13}C$ NMR (126 MHz, DMSO-$d_6$): $\delta$ 155.73, 148.63, 148.13, 138.56, 137.53, 129.84, 129.74, 129.64, 129.57, 128.80, 128.71, 128.60, 127.35, 126.80, 125.23, 125.09, 118.78.

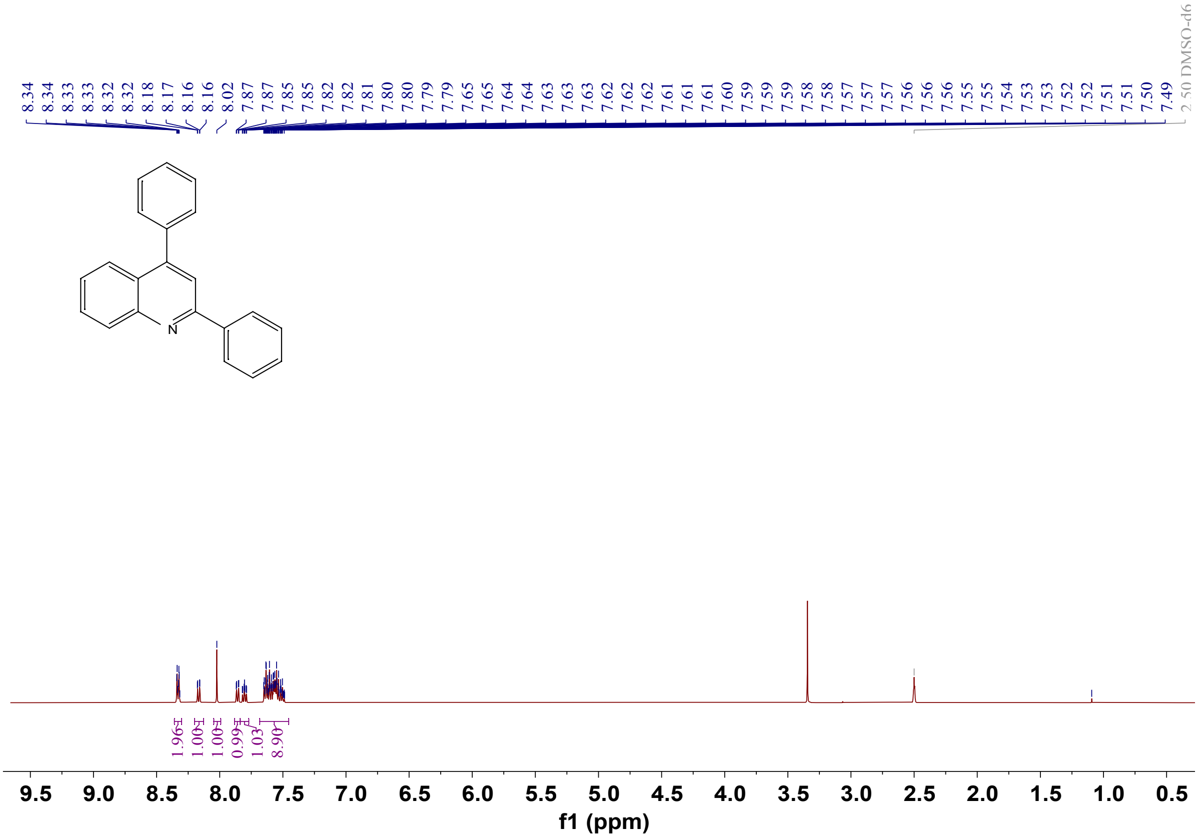


**$^{1}$H NMR spectrum of AI-1 (500 MHz, DMSO-$d_6$).**

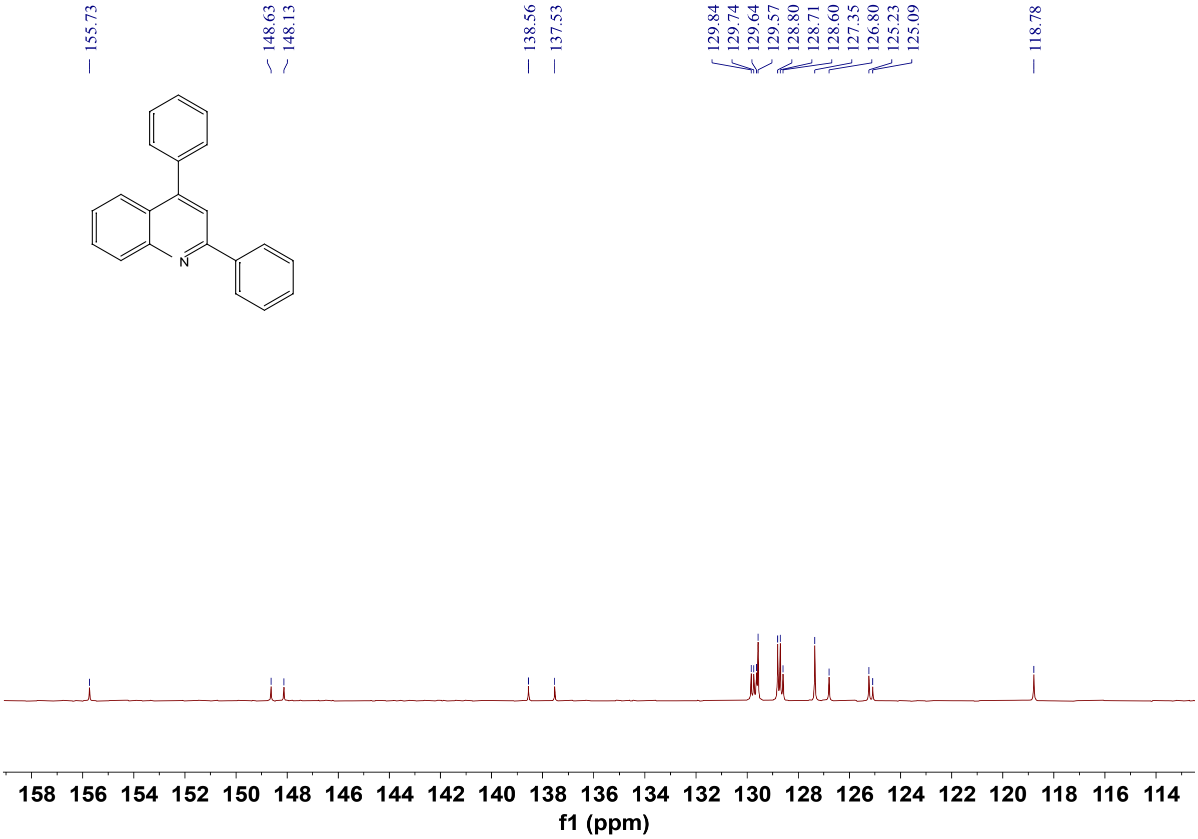


**$^{13}$C NMR spectrum of AI-1 (126 MHz, DMSO-$d_6$).**

### Supplementary Note 8 | Target-class discrimination of ECFP4 recovery

Recovery can be decomposed into the part explained by generic similarity to reference actives and the part that depends on which target a molecule was generated for. The difference between the observed recovery and its value under shuffled molecule-to-target assignment (1,000 permutations) isolates the second part. On the protein benchmark the largest difference was for DiffSBDD (0.077 against a null of 0.380), followed by Nucleic2smol (0.019 against 0.637). On the RNA test set Nucleic2smol gave the largest difference (0.037 against 0.180); the remaining methods lay between $-0.076$ and 0.019. These differences are small for every method and do not indicate a difference in target selectivity. Separating selectivity from the composition of the generated library would require comparing the similarity of molecules generated for different targets with that of the reference ligands of those targets, which this benchmark does not provide. The quantity is not used as an axis in Figs. 2 or 3.

### Supplementary Table 1 | Chemical overlap of benchmark reference and generated molecules with the training data

Exact canonical identity and maximum ECFP4 Tanimoto similarity (TS; Morgan radius 2, 2,048 bits, no chirality) were measured against the fine-tuning training partition and the ligand-only pretraining library. **A**, reference active ligands. **B**, Nucleic2smol generated molecules. In Panel B, all entries are percentages with 95% Wilson intervals; the pretraining rows are estimated from a stratified sample of generated molecules (Methods), whereas the fine-tuning rows use all unique generated molecules. Percentages are over the $n$ given for that benchmark. The pretraining library carries no target–pocket labels, so the pretraining rows measure similarity to the ligand chemical space; they do not measure exposure to the evaluated target–ligand associations. Exact identity is a lower bound on chemical familiarity because different SMILES can encode equivalent structures.

#### Panel A. Reference active ligands

| Benchmark | $n$ | Training source | Exact match, $n$ (%) | ECFP4-TS $\geq 0.5$, $n$ (%) |
| --- | --- | --- | --- | --- |
| DUD-E | 35,237 | Fine-tuning | 761 (2.2) | 12,818 (36.4) |
| | | Pretraining | 3,240 (9.2) | 31,722 (90.0) |
| RNA test set | 50 | Fine-tuning | 9 (18.0) | 29 (58.0) |
| | | Pretraining | 2 (4.0) | 36 (72.0) |

#### Panel B. Nucleic2smol generated molecules

| Benchmark | $n$ | Training source | Exact match, % | ECFP4-TS $\geq 0.5$, % |
| --- | --- | --- | --- | --- |
| DUD-E | 102,471 | Fine-tuning | 0.08 (0.06–0.10) | 7.3 (7.1–7.4) |
| | | Pretraining | 0.36 (0.32–0.39) | 26.5 (25.2–27.9) |
| RNA test set | 34,834 | Fine-tuning | 0.16 (0.13–0.21) | 6.0 (5.7–6.2) |
| | | Pretraining | 0.44 (0.38–0.51) | 16.8 (15.8–17.9) |

### Supplementary Table 2 | Structure-identifier exclusion sensitivity

The curated complex list was cross-checked against the training and validation partitions. Two of the 27 benchmark identifiers match training records and eleven others match validation records. Recovery was recomputed from the complete generated-output similarities after identifier exclusions, without generation, docking or model updates. The reported values are deterministic summaries of those target-level results.

| Subset | Method | Targets | Recovery |
| --- | --- | --- | --- |
| All | Nucleic2smol | 27 | 0.218 |
| | MolCRAFT | | 0.060 |
| | Pocket2Mol | | 0.081 |
| | ED2Mol | | 0.078 |
| Exclude training IDs | Nucleic2smol | 25 | 0.235 |
| | MolCRAFT | | 0.061 |
| | Pocket2Mol | | 0.087 |
| | ED2Mol | | 0.084 |
| Exclude training and validation IDs | Nucleic2smol | 14 | 0.131 |
| | MolCRAFT | | 0.069 |
| | Pocket2Mol | | 0.034 |
| | ED2Mol | | 0.059 |

### Supplementary Table 3 | Scaffold counts at matched library sizes

Existing outputs were filtered using docking score $< -8$ kcal mol$^{-1}$, QED $> 0.5$, SA $< 5$ and SEI $> 0.1$. Unique canonical molecules were pooled by benchmark and method. Each subsample contains the smallest available method-specific number of retained unique molecules for that benchmark. Counts are non-chiral Bemis–Murcko scaffolds; acyclic molecules are included in the sampling denominator, but their empty scaffold is not counted. Intervals are the 2.5th–97.5th percentiles over 1,000 samples without replacement (seed 42), not uncertainty across training runs.

| Benchmark | Method | Matched molecules | Mean scaffolds | Sampling interval |
|---|---|---|---|---|
| RNA test set | Nucleic2smol | 301 | 292.8 | [286, 298] |
| | MolCRAFT | | 287.0 | [287, 287] |
| | Pocket2Mol | | 216.3 | [202, 229] |
| | ED2Mol | | 245.3 | [240, 251] |
| DUD-E | Nucleic2smol | 4,262 | 3,647.5 | [3,604, 3,688] |
| | MolCRAFT | | 4,046.6 | [4,023, 4,070] |
| | Pocket2Mol | | 2,418.9 | [2,396, 2,442] |
| | ED2Mol | | 2,795.0 | [2,795, 2,795] |

### Supplementary Table 4 | Notation

| **Symbol** | **Meaning** |
| --- | --- |
| $L = (\mathbf{X}, \mathbf{V})$ | ligand with $n$ heavy atoms |
| $n$ | number of ligand heavy atoms |
| $\mathbf{X} \in \mathbb{R}^{n \times 3}$ | ligand atomic coordinates |
| $\mathbf{V} \in \{1, \ldots, K\}^n$ | ligand atom types |
| $K = 13$ | number of atom-type classes (element $\times$ aromaticity) |
| $t \in (0, 1)$ | Bayesian-flow time |
| $(\boldsymbol{\mu}_t, \boldsymbol{\theta}_t)$ | Bayesian-flow state: coordinate belief mean and atom-type belief |
| $\gamma(t) = 1 - \sigma_1^{2t}$ | coordinate accuracy schedule |
| $\sigma_1 = 0.03$ | coordinate noise schedule parameter |
| $\beta_1 = 1.5$ | atom-type schedule parameter |
| $\mathcal{P}$ | pocket point set (fine-tuning and inference) |
| $\mathcal{E}$ | electron-density point set (pretraining and teacher) |
| $M$ | number of sampled electron-density points |
| $\rho_0$ | electron-density threshold |
| $f_\phi$ | shared graph-transformer generator, parameters $\phi$ |
| $\hat{\mathbf{x}}$ | predicted clean coordinates (Dirac output) |
| $\hat{\mathbf{p}}_0$ | predicted clean atom-type distribution |
| $\mathbf{e}_{\mathbf{X}}$ | one-hot encoding of the true atom types |
| $w(t) = \mathrm{sigmoid}(10(t - 0.5))$ | time-dependent alignment weight |
| $\bar{g}$ | mini-batch mean of $w(t)$ |
| $w_i$ | per-molecule loss weight (10 for nucleic-acid records, 1 otherwise) |
| $\mathcal{L}_{\mathrm{coord}},\ \mathcal{L}_{\mathrm{type}}$ | primary coordinate and atom-type losses |
| $\mathcal{L}_{\mathrm{align}}$ | teacher–student alignment loss |
| $\mathcal{L}_{\mathrm{contrastive}}$ | cross-view contrastive loss |
| $\alpha_i$ | sampling step size at reverse step $i$ |
| $N$ | number of reverse sampling steps (100) |

### Supplementary Table 5 | DNA sequences used in this study

Oligonucleotides were purchased HPLC-purified from Sangon Biotech (Shanghai, China). The KRAS promoter G-quadruplex was annealed in 10 mM Tris–HCl (100 mM KCl, pH 7.4) at 90 °C for 5 min and slowly cooled to 4 °C; the primers were used for quantitative reverse-transcription PCR with GAPDH as the endogenous reference.

| Sequence name | Sequence ($5'$ to $3'$) |
| --- | --- |
| KRAS | TGAGGGCGGTGTGGGAATAGGGAA |
| KRAS-Forward | CAGTAGACACAAAACAGGCTCAG |
| KRAS-Reverse | TGTCGGATCTCCCTCACCAATG |

### Supplementary Table 6 | PDB entry modality and base-composition check

All 718 valid indices map to 474 unique PDB entries with retrievable RCSB polymer annotations (retrieved 13 October 2026). An entry is labelled hybrid when it contains a hybrid polymer entity or both DNA and RNA polymer entities; otherwise it is RNA or DNA according to its polymer type. Full-entry annotations do not identify the chain surrounding each specific ligand, so the breakdown below is an entry-level annotation. The hybrid annotations correspond to entries 2DQQ, 2DQP, 2DQO and 2H0Z (seven ligand records in total).

| **Record-level base composition** | **Records** |
| --- | :---: |
| Uridine present | 383 |
| Thymidine present | 226 |
| Both uridine and thymidine | 0 |
| Only A, C or G | 109 |
| Total | 718 |

Record-level split counts are given in Extended Data Table 7; the entry-level annotation here verifies that the RNA, DNA and hybrid labels are consistent with the deposited polymers. Each record carries its PDB identifier, ligand identity, preprocessing status and split. Entry-level modality, polymer types, source and retrieval date were taken from the RCSB annotation, with the deposited sequences retained. No record index is shared between the training and validation partitions. The nucleic-acid set has no held-out test partition; model evaluation uses the external RNA test set.

### Supplementary Table 7 | Structure identifiers of the training, validation and evaluation partitions

Every structure that contributes a fine-tuning record is listed once, with the partition it belongs to. The 27 evaluable SMRTNet targets are listed separately and appear in neither partition. No structure identifier is shared between the training and the validation partition, and no evaluation target occurs in either.

| **Partition** | **Structure identifiers** |
| --- | --- |
| Training (248 structures, 353 records) | 101d, 102d, 121d, 127d, 128d, 130d, 146d, 159d, 166d, 182d, 195d, 198d, 1am0, 1aw4, 1bp8, 1byj, 1cp8, 1d43, 1d44, 1d63, 1d83, 1d85, 1d86, 1db6, 1dj6, 1dpl, 1dvl, 1eht, 1ei2, 1fdg, 1fhy, 1fhz, 1fms, 1i5v, 1i9v, 1jtl, 1jux, 1k2z, 1l1h, 1lc4, 1ley, 1lvj, 1mwl, 1nzm, 1o15, 1o9m, 1pbr, 1pik, 1prp, 1q8n, 1qd3, 1qv4, 1qv8, 1raw, 1rqy, 1vaq, 1vtj, 1vzk, 1xcs, 1xcu, 1z3f, 1zph, 1zpi, 203d, 204d, 207d, 224d, 227d, 245d, 261d, 263d, 268d, 282d, 289d, 296d, 298d, 2arg, 2b2b, 2b3e, 2des, 2dnd, 2dpb, 2dpc, 2dqo, 2dqp, 2dqq, 2ees, 2eet, 2eeu, 2eev, 2eew, 2esi, 2et3, 2et5, 2et8, 2f4s, 2fcx, 2fcy, 2gb9, 2gvr, 2h0z, 2i2i, 2i5a, 2ie1, 2jwq, 2k4l, 2kk5, 2kvy, 2kx8, 2l1v, 2l8h, 2loa, 2lyg, 2m4q, 2miy, 2ms6, 2nlm, 2o3v, 2o3w, 2oey, 2pik, 2xo0, 2xo1, 2ydh, 2ygh, 302d, 303d, 304d, 305d, 308d, 311d, 334d, 358d, 360d, 375d, 378d, 3ajl, 3c2j, 3c44, 3d0u, 3dig, 3dil, 3dim, 3dio, 3diq, 3dir, 3diy, 3diz, 3dj0, 3ds7, 3dvv, 3e5c, 3e5e, 3em2, 3eqw, 3eru, 3es0, 3et8, 3eui, 3eum, 3ey0, 3f2t, 3f30, 3fo4, 3fo6, 3ft6, 3gca, 3gjj, 3got, 3gx2, 3gx5, 3gx7, 3q50, 3skt, 3u08, 3u0u, 453d, 474d, 4agz, 4ah0, 4b5r, 4fel, 4fen, 4feo, 4fep, 4gpy, 4itd, 4lx6, 4mnb, 4nya, 4nyb, 4nyc, 4nyd, 4ocd, 4p20, 4u8a, 4u8b, 4u8c, 4xwf, 4z4b, 5c7w, 5fjc, 5fk1, 5fk2, 5fk3, 5fk4, 5fk5, 5fk6, 5fkd, 5fke, 5fkf, 5fkg, 5fkh, 5swe, 5t4w, 5vj9, 5zej, 6j2w, 6kxz, 6m4t, 6qir, 6qis, 6ubu, 6uc7, 6uc8, 6uc9, 6vui, 7cps, 7csk, 7e9i, 7eaf, 7edl, 7edt, 7eom, 7ku4, 7kwk, 7lnf, 7oaw, 7tzs, 7tzt, 7z9p, 8ed6, 8edb, 8f4o, 8w7w, 8xgw, 8xic, 9ft8 |
| Validation (226 structures, 365 records) | 110d, 151d, 1agl, 1d33, 1d54, 1d67, 1da9, 1dl8, 1ick, 1j7t, 1k2l, 1k9g, 1on5, 1p20, 1qda, 1vtf, 1y26, 236d, 274d, 2et0, 2et4, 2gjb, 385d, 386d, 3f2w, 3f2x, 3fx8, 3gao, 3gdd, 3ger, 3ges, 3gjh, 3gog, 3i1d, 3n4o, 3nyp, 3q3z, 3sd3, 3slm, 3sux, 3td1, 403d, 465d, 473d, 482d, 4e8m, 4e8p, 4e8r, 4e8v, 4f8v, 4faq, 4fau, 4fb0, 4gpw, 4gpx, 4gxy, 4i9v, 4ij0, 4jf2, 4jiy, 4k32, 4kqy, 4l81, 4lvv, 4lvw, 4lvx, 4lvz, 4lw0, 4o5x, 4oqu, 4p3s, 4qk8, 4qka, 4qlm, 4qln, 4rzd, 4tzx, 4tzy, 4xnr, 4xw7, 4yb0, 4znp, 5c7u, 5d5l, 5dhb, 5dhc, 5hbw, 5hbx, 5kpy, 5krg, 5l00, 5lig, 5nex, 5swd, 5ued, 5uza, 5v0h, 5v0j, 5w77, 5xew, 5xjw, 5xz1, 5yze, 5z1h, 5z1i, 5z71, 6bna, 6c8d, 6c8i, 6c8j, 6c8n, 6c8o, 6cc1, 6ck4, 6dmc, 6dmd, 6dme, 6e1t, 6e1w, 6fz0, 6hag, 6hbt, 6jbf, 6jwe, 6k3y, 6n5k, 6n5n, 6n5o, 6n5p, 6n5q, 6n5s, 6n5t, 6p2h, 6qiq, 6qit, 6qiv, 6qn3, 6svs, 6t3n, 6t3s, 6tb7, 6tf0, 6tf1, 6tfe, 6tff, 6tfh, 6u89, 6uet, 6wtl, 6wtr, 6xkn, 6xko, 6yl5, 7d7w, 7d7x, 7d7y, 7d7z, 7e9e, 7edm, 7elp, 7elq, 7elr, 7els, 7eog, 7eoh, 7eoj, 7eol, 7eon, 7eoo, 7eop, 7kbw, 7kbx, 7lne, 7lng, 7msv, 7oa3, 7oav, 7oax, 7rex, 7rwr, 7tzu, 7v9e, 7w9n, 7wgw, 7wi9, 7wib, 7wie, 7x8m, 7xd7, 7yc8, 7zj4, 8bna, 8dhc, 8eda, 8f42, 8fb3, 8fdq, 8gp7, 8hd6, 8hd7, 8hze, 8hzm, 8i7n, 8keb, 8ked, 8ols, 8olv, 8om0, 8rul, 8run, 8sx6, 8sxl, 8syk, 8t5o, 8tkk, 8twh, 8vpv, 8wa4, 8wq7, 8xze, 8xzl, 8xzm, 8xzn, 8xzo, 8xzq, 9fn2 |
| Evaluation targets, absent from both partitions (27 targets) | 8d5o, 3f2q, 8d5l, 1yit, 8d2b, 6wzs, 2o3x, 6e1v, 2lwk, 6wzr, 5c45, 3irw, 6e1s, 2ogo, 8d2a, 8d28, 2g9c, 6e1u, 2ku0, 1yrj, 2ogn, 3bnq, 5xi1, 3f4g, 2ktz, 2kxm, 6dn2 |

### Supplementary Table 8 | Training-scaffold overlap of screened molecules

Percentages use unique retained molecules as the denominator and indicate whether their non-chiral Bemis–Murcko scaffold occurs in the fine-tuning training partition or ligand-only pretraining library. The comparison is asymmetric and stricter for Nucleic2smol: every method’s retained molecules are matched against Nucleic2smol’s fine-tuning and pretraining libraries; the Nucleic2smol row measures its own training chemistry, whereas other rows measure overlap with Nucleic2smol’s. A baseline scoring lower than Nucleic2smol generates chemistry that is less represented in Nucleic2smol’s training data; the score does not indicate whether that baseline avoids its own training data. External generators’ training sets are not covered.

| Benchmark | Method | Unique retained molecules | FT scaffold match | PT scaffold match |
| --- | --- | --- | --- | --- |
| DUD-E | ED2Mol | 4,262 | 20.2% | 41.1% |
| | MolCRAFT | 9,012 | 4.8% | 9.3% |
| | Nucleic2smol | 32,400 | 13.5% | 24.5% |
| | Pocket2Mol | 5,039 | 7.7% | 14.9% |
| RNA test set | ED2Mol | 343 | 19.5% | 46.6% |
| | MolCRAFT | 301 | 8.0% | 12.6% |
| | Nucleic2smol | 6,618 | 7.2% | 12.9% |
| | Pocket2Mol | 1,523 | 18.5% | 30.0% |

### Supplementary Algorithm 1 | Nucleic2smol sampling

Pseudocode of the sampler used for all reported results; symbols and hyperparameters are defined in Methods. The sampler runs for $N = 100$ steps from the prior $\boldsymbol{\mu}_{\text{coord}} = \mathbf{0}$, $\boldsymbol{\theta}_{\text{type}} = \mathbf{1}/K$.

---

Nucleic2smol sampling procedure

---

Initialise $\boldsymbol{\mu}_{\text{coord}}^{(0)} = \mathbf{0}$, $\boldsymbol{\theta}_{\text{type}}^{(0)} = \mathbf{1}/K$<br>
**for** $i = 1$ to $N$ **do**<br>
 $t = (i - 1)/N$<br>
 $\hat{\mathbf{x}}^{(i)}, \hat{\mathbf{e}}^{(i)} = \text{Model}(\boldsymbol{\mu}_{\text{coord}}^{(i-1)}, \boldsymbol{\theta}_{\text{type}}^{(i-1)}, t, \text{condition})$<br>
 Draw the output atom-type class $k \sim \hat{\mathbf{e}}^{(i)}$ (bookkeeping only; not fed back into the state)<br>
 $\boldsymbol{\mu}_{\text{coord}}^{(i)} \leftarrow \gamma(t_{\text{next}})\hat{\mathbf{x}}^{(i)} + \sqrt{\gamma(t_{\text{next}})(1 - \gamma(t_{\text{next}}))}\,\boldsymbol{\epsilon}_{\text{coord}}$, with $t_{\text{next}} = i/N$, $\gamma(t) = 1 - \sigma_1^{2t}$, $\boldsymbol{\epsilon}_{\text{coord}} \sim \mathcal{N}(\mathbf{0}, \mathbf{I})$<br>
 $\boldsymbol{\theta}_{\text{type}}^{(i)} \leftarrow \text{softmax}\big(\beta_1 t_{\text{next}}^2 (K\hat{\mathbf{e}}^{(i)} - \mathbf{1}) + \sqrt{\beta_1 t_{\text{next}}^2 K}\,\boldsymbol{\epsilon}_{\text{type}}\big)$, with $\boldsymbol{\epsilon}_{\text{type}} \sim \mathcal{N}(\mathbf{0}, \mathbf{I})$<br>
**end for**<br>
$\hat{\mathbf{x}}_{\text{final}}, \hat{\mathbf{e}}_{\text{final}} = \text{Model}(\boldsymbol{\mu}_{\text{coord}}^{(N)}, \boldsymbol{\theta}_{\text{type}}^{(N)}, t = 1, \text{condition})$<br>
**return** $\hat{\mathbf{x}}_{\text{final}}, \hat{\mathbf{e}}_{\text{final}}$

---
